# Non-canonical Calcineurin B signaling governs developmental synapse elimination during circuit remodeling

**DOI:** 10.64898/2026.11.30.768956

**Authors:** Samuel Liu, Kellianne Alexander, Emily Norman, Michael M. Francis

## Abstract

Synapse elimination is a critical process in the refinement of immature neural circuits during nervous system maturation. We identified the Calcineurin (CaN) regulatory subunit, Calcineurin B */cnb-1*, as a downstream target of the SATB-like transcriptional regulator DVE-1 in a synapse elimination program responsible for the remodeling of *Caenorhabditis elegans* GABAergic circuitry. GABA-specific expression of *cnb-1* partially rescues the synapse elimination defects of *dve-1(uf171)* mutants and loss of *cnb-1* prolongs the persistence of juvenile postsynaptic receptor clusters, implicating CNB-1 in the progression of synapse elimination. Spatiotemporal degradation experiments showed DVE-1 and CNB-1 are sequentially required prior to the onset of and during circuit remodeling, respectively. Unexpectedly, mutation of the CaN catalytic subunit Calcineurin A/*tax-6* function failed to alter synapse elimination, suggesting a model where CNB-1 promotes synapse elimination independently of CaN phosphatase activity. Together, our findings identify CNB-1 as a critical downstream effector of DVE-1 and uncover a previously unappreciated CaN-independent role for Calcineurin B in developmental synapse elimination.

## INTRODUCTION

The assembly of mature neural circuits often requires considerable reorganization of juvenile synaptic connections during neurodevelopment. Across phylogeny, immature neuronal networks undergo periods of circuit remodeling in which supernumerary or inappropriate synaptic connections are selectively eliminated while new connections are stabilized or expanded and incorporated into mature circuits. The elimination of juvenile synapses is a key feature of developmental circuit remodeling and contributes to the refinement of connectivity in systems as diverse as vertebrate cortex, neuromuscular junction, as well as invertebrate nervous systems (1–4). Defects in developmental synapse elimination have also been implicated in neurodevelopmental disorders, highlighting the importance of understanding the molecular mechanisms that coordinate this process (1, 5). Although substantial progress has been made in identifying cellular mechanisms that contribute to synapse removal, how these pathways are integrated into temporally coordinated developmental programs remains incompletely understood.

Our studies seek to address this question in the nematode *Caenorhabditis elegans*, a powerful system for investigating the molecular logic of developmental circuit remodeling. Its nervous system exhibits a highly stereotyped developmental program, defined cell lineages, and genetically accessible circuitry that can be visualized at single-synapse resolution in intact animals. Approximately 80 of the 302 neurons in the mature *C. elegans* nervous system are added during postembryonic development after hatch (6–8). More than fifty of these are motor neurons that are incorporated into pre-existing juvenile motor circuits through extensive structural remodeling (9–11).

One of the most striking examples occurs in the GABAergic dorsal D-class (DD) motor neurons. After hatch, GABAergic DD motor neurons receive cholinergic synaptic inputs in the dorsal nerve cord and form GABAergic outputs onto ventral body wall muscles. Following the first larval stage of development, DD neurons remodel their connectivity: juvenile cholinergic inputs are eliminated from the dorsal dendritic processes, new cholinergic inputs are established ventrally, and presynaptic GABAergic outputs relocate from ventral to dorsal processes (2, 10, 12–14). Importantly, the remodeling of DD circuitry occurs in the absence of overt morphological restructuring, offering a unique opportunity to investigate neuron-intrinsic mechanisms that govern synapse elimination. Previous studies have identified several mechanisms that contribute to the remodeling of presynaptic DD GABAergic terminals, including activity-dependent pathways, calcium signaling, and protein degradation (15–22). However, substantially less is known about the mechanisms that promote the elimination of juvenile cholinergic synaptic inputs from remodeling dendrites of DD neurons.

To investigate the remodeling of cholinergic synaptic inputs, our laboratory previously established an approach based on the visualization of GFP-tagged acetylcholine receptor (AChR) complexes in DD neurons (16, 23, 24). GFP-labeled receptor clusters in DD neurons are apposed by presynaptic cholinergic synaptic vesicle clusters (25, 26), and undergo dorsoventral reorganization during remodeling (16, 27). Furthermore, mutations that disrupt the clustering of these receptors impair DD neuron calcium responses to presynaptic cholinergic stimulation (25–28), demonstrating that they indicate structural and functional synaptic inputs. We previously showed that the conserved SATB-like homeodomain transcriptional regulator DVE-1 acts cell autonomously in GABAergic neurons to direct the elimination of juvenile cholinergic synapses during remodeling (27). However, the downstream targets that DVE-1 acts upon to direct synapse elimination remain incompletely defined.

Our studies here provide evidence that DVE-1 regulates developmental synapse elimination at least in part through transcriptional control of Calcineurin B/*cnb-1* expression. We show that DVE-1 promotes the expression of *cnb-1* in remodeling GABAergic DD neurons and that CNB-1 functions cell autonomously to facilitate the elimination of juvenile postsynaptic receptor clusters. Our experiments reveal distinct developmental requirements for DVE-1 and CNB-1, with DVE-1 acting prior to remodeling and CNB-1 functioning during the remodeling period itself. Together with the catalytic A subunit, Calcineurin B forms the highly conserved, calcium-responsive Calcineurin phosphatase (29, 30). Surprisingly, CNB-1 regulates synapse elimination independently of the Calcineurin A catalytic subunit TAX-6, suggesting a noncanonical role for CNB-1 during circuit remodeling. Together, our findings reveal a mechanism through which a developmental transcriptional program engages a neuron-intrinsic pathway for the execution of synapse elimination through CNB-1.

## RESULTS

### DVE-1 regulates *cnb-1* expression in GABAergic DD motor neurons

Our prior work showed that the homeodomain transcription factor DVE-1 governs juvenile synapse elimination during the developmental remodeling of GABAergic DD motor neurons (27). To pursue potential mechanisms, we analyzed chromatin immunoprecipitation sequencing (ChIP-seq) data available from the modENCODE consortium (31). DVE-1 binding signal was present in the promoter regions of 1044 genes, suggesting putative transcriptional targets of DVE-1, though we note overexpression of DVE-1::GFP could impact this analysis. We observed that 627 of these potential DVE-1 targets show significant expression in GABAergic neurons based on available RNA-seq data (32, 33). Amongst the genes with significant GABAergic expression, we focused on a subset of genes identified from our analysis with known synapse-related functions. We were particularly intrigued by the potential for DVE-1 regulation of the *cnb-1*/Calcineurin B gene because of its prior implication in plasticity-related processes at synapses (15, 34–37). *cnb-1* encodes the sole *C. elegans* ortholog of the regulatory Calcineurin B subunit of the Calcineurin phosphatase complex (29, 38, 39). The DVE-1::GFP ChIP-seq peak we identified (**Figure 1A**) within the promoter region of *cnb-1* is located roughly 600 bp upstream of the *cnb-1* transcriptional start, suggesting potential DVE-1 regulation of *cnb-1* expression. To evaluate this possibility, we first measured whole animal *cnb-1* transcript levels from L1 stage wild type and *dve-1* mutants using quantitative RT-PCR. We found that *cnb-1* expression is reduced by roughly 32% in L1 stage *dve-1* mutants compared to wild type (**Figure 1A**). We also noted increased variability in *cnb-1* expression levels in L1 stage *dve-1* mutants, perhaps suggesting heightened dynamics in *cnb-1* expression prior to or during the period of remodeling. *dve-1* is expressed in the intestine and a small subset of neurons at L1 stage, including 6 GABAergic DD neurons (27, 40, 41), while *cnb-1* is expressed throughout the nervous system, body wall muscles, hypodermis and intestine (29, 33, 38, 39). As *cnb-1* is expressed more broadly compared with *dve-1*, we sought to directly evaluate *cnb-1* expression in GABAergic neurons of *dve-1* mutants. We engineered an endogenous *cnb-1* transcriptional reporter by genome insertion of splice-linked GFP sequence in the *cnb-1* locus (*cnb-1::SL2::gfp*). We observed broad *cnb-1::SL2::gfp* fluorescence in the neurons, body wall muscle, hypodermal and vulval cells of L4 stage wild-type animals, consistent with previous reports. We did not observe striking tissue-level *cnb-1::SL2::gfp* expression differences in *dve-1* mutants, consistent with the modest decrease in *cnb-1* we observed from qPCR of whole animals. However, prior to the period of remodeling (10 hrs post-hatch), we found that *cnb-1::SL2::gfp* fluorescence is reduced by nearly 50% in DD neurons of *dve-1* mutants compared with wild type (**Figure 1B,C**). In contrast, other (non-DD) ventral nerve cord (VNC) motor neurons did not show significant differences in *cnb-1* expression between wild type and *dve-1* mutants prior to the period of remodeling (**Figure 1C**). These findings are consistent with the restricted expression of *dve-1* to DD GABAergic motor neurons in the L1 stage ventral nerve cord. Notably, we also did not observe a significant effect of *dve-1* mutation on the expression of *cnb-1* in GABAergic motor neurons following remodeling (**Figure S1**), suggesting that DVE-1 is important for increasing *cnb-1* expression in DD neurons prior to remodeling, but may be less stringently required after remodeling.

**Figure 1.**
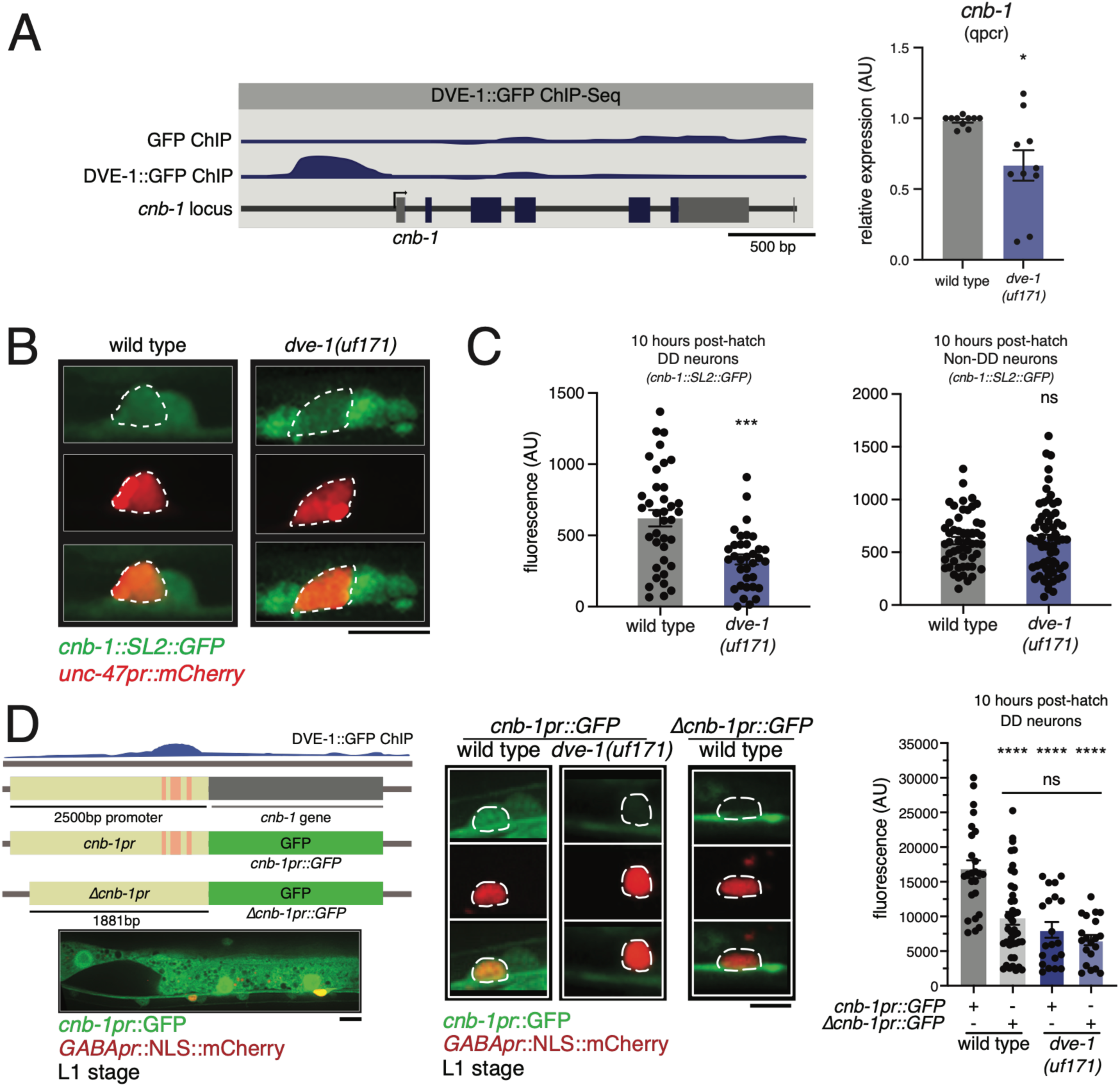
The homeodomain protein DVE-1 regulates *cnb-1* expression in GABAergic neurons. (A) Left, ChIP-Seq peaks for GFP and DVE-1::GFP in the *cnb-1* genomic locus and upstream regulatory regions. Data are available from the modENCODE project (Boyle et al. 2014). Right, quantitative RT-PCR analysis of *cnb-1* expression in L1 stage wildtype and *dve-1(uf171)* mutants. Bars indicate mean ± SEM. *p<0.05, Welch’s t-test. (B) Confocal fluorescence images of L1 stage (10 hours post-hatch) ventral cord motor neurons expressing genome-edited *cnb-1::SL2::GFP* (green) with the GABAergic neuron marker *unc-47pr::mCherry* (red) in the wild type and *dve-1* mutants. White segmented circles indicate DD GABAergic cell bodies. Scale bar, 1 µm. (C) Quantification of *cnb-1::SL2::GFP* fluorescence intensity in L1 stage GABAergic DD motor neurons (left) versus other non-DD ventral cord neurons (right) of wild type and *dve-1* mutants. Each point indicates a single neuron cell body. Bars indicate mean ± SEM. ***p<0.001, ns: not significant, Two-tailed Mann-Whitney test. (D) Left top, schematic of *cnb-1* promoter region and DVE-1::GFP ChIP-seq peaks aligned with regulatory sequences included in a *cnb-1* transcriptional reporter (*cnb-1pr::GFP*) and a modified reporter lacking putative DVE-1 binding motifs (Δ*cnb-1pr::GFP*). Orange shading indicates sequences within the *cnb-1* promoter region conserved between *C. elegans* and *C. briggsae* and containing putative DVE-1 binding motifs. 2500 bp upstream of the *cnb-1* start are included in the *cnb-1pr::GFP* construct. Left bottom, representative image of an L1 stage wild type animal expressing *cnb-1pr::GFP;GABApr::NLS::mCherry*(*unc-47* promoter labeling nuclei of GABAergic neurons, red). Scale bar, 5µm. Center, representative images of L1 stage ventral nerve cord motor neuron cell bodies from animals expressing either *cnb-1pr::GFP* or Δ*cnb-1pr::GFP* together with *GABApr::NLS::mCherry* (*unc-47* promoter labeling the nuclei of GABAergic neurons, red). Dashed white outline indicates nucleus. Scale bar, 5 µm. Right, Quantification of *cnb-1pr::GFP* or *Δcnb-1pr::GFP* fluorescence in L1 stage GABAergic motor DD neurons of wild type and *dve-1(uf171)* mutants. Each point indicates a single neuron cell body. Bars indicate mean ± SEM. ****p<0.0001. ns: not significant, ANOVA with Dunnett’s multiple comparisons test.

Prior *de novo* motif discovery analysis identified four sequences overrepresented in the DVE-1 binding peaks (27, 42). As transcriptional regulation of *cnb-1* is likely conserved between closely related nematode species, we performed a comparative analysis of the *C. elegans* and *C. briggsae cnb-1* promoter regions. We noted 3 short regions that share nearly complete identity (**Figure S2**), suggesting these sequences may represent conserved regulatory elements. One of these conserved regions contains three predicted DVE-1 binding motifs (CGAGACC, GAGAGACGC, TTTTCTCTGCG), with another predicted DVE-1 binding region located immediately adjacent (**Figure S2**). To test their requirement in DVE-1 regulation of *cnb-1* expression, we generated a *cnb-1* transcriptional reporter lacking these homologous *cnb-1* promoter sequences (Δ*cnb-1pr::gfp*). Consistent with our analysis of the endogenous *cnb-1::SL2::gfp* reporter, a control transgenic *cnb-1pr::gfp* transcriptional reporter was broadly expressed in the nervous system and other tissues, including in ventral nerve cord motor neurons (**Figure 1D**). As expected, we observed that *cnb-1pr::gfp* expression was significantly reduced in the GABAergic DD neurons of *dve-1* mutants (**Figure 1D**). Removal of the *cnb-1* promoter sequences conserved between *C. elegans* and *C. briggsae* (Δ*cnb-1pr::gfp*) decreased the average fluorescence in wild type DD neurons by roughly 40% (**Figure 1D**). Notably, Δ*cnb-1pr::gfp* fluorescence was not further reduced by the *dve-1* mutation. We also found no significant differences in Δ*cnb-1pr::gfp* expression in other (non-DD) ventral cord motor neurons of *dve-1* mutants compared with wild type (**Figure S1**). Overall, our *cnb-1* expression analysis demonstrates that DVE-1 governs *cnb-1* expression in L1 stage GABAergic DD motor neurons immediately prior to remodeling, likely acting through conserved motifs in the *cnb-1* promoter region.

### Loss of CNB-1 delays the elimination of juvenile post-synaptic receptor clusters during remodeling

Using DD motor neuron specific expression of the GFP-tagged ACR-12 AChR subunit, we previously showed that post-synaptic receptor clusters are redistributed from dorsal to ventral neurites during an approximately 8 hr period of remodeling, occurring roughly 14-22 hrs after hatch. During this period, dorsal receptor clusters are eliminated and newly formed ventral receptor clusters emerge (16) (**Figure 2A**). In addition, we previously demonstrated that these receptor clusters indicate structural and functional synaptic contacts (27). To assess a potential role for CNB-1 in the remodeling of synaptic inputs to GABAergic DD motor neurons, we investigated the developmental redistribution of synaptically localized AChR clusters in DD GABAergic dendrites of an available *cnb-1* loss of function mutant, *cnb-1(ok276)* (**Figure 2**).

**Figure 2.**
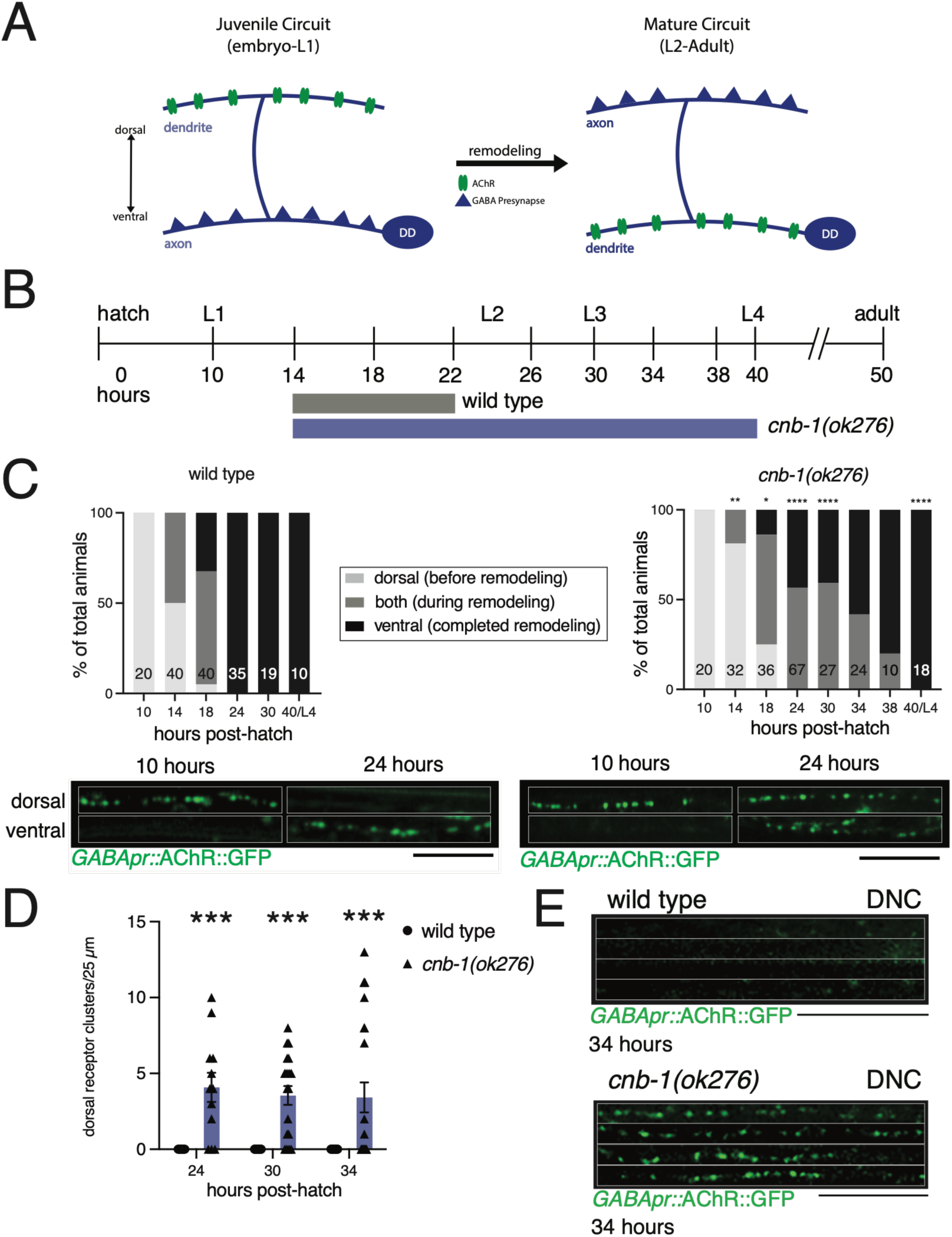
Mutation of *cnb-1*/Calcineurin B delays synapse elimination during remodeling. (A) Schematic depicting motor circuit pre- (left) and post-remodeling (right). (B) Timeline of remodeling. Approximate timing of transitions between larval stages and to adulthood are indicated. Bars indicate the approximate duration of DD synaptic remodeling for wild type (grey) and *cnb-1* mutants (blue). The elimination of dorsal cord iAChR clusters is delayed in *cnb-1* mutants. (C) Top, quantification of iAChR remodeling in the DD neurons of wild type (left) and *cnb-1* mutants (right). Percentages are calculated according to the dorsoventral distribution of iAChR clusters as dorsal only (light grey), dorsal and ventral (dark grey), or ventral only (black). Bottom, representative images of dorsal and ventral iAChR clusters for wild type (left) and *cnb-1* mutants (right) at the times indicated. *p<0.05, **p<0.01, ****p<0.0001, Fisher’s exact test. Scale bar, 5 µm. (D) Quantification of iAChR clusters in the dorsal processes of DD neurons for L2 (24 hours), L3 (30 hours) and L3 (34 hours) stage wild type (grey) and *cnb-1 (ok276)* mutants (blue). iAChRs are not properly eliminated from the dorsal nerve cord of L2 and L3 stage *cnb-1* mutants. Bars indicate mean ± SEM. ***p<0.001, Two-tailed Mann Whitney test. (E) Representative images of dorsal nerve cord iAChR clusters for L3 stage (34 hours) wild type and *cnb-1(ok276)* mutants. Scale bar, 10 µm.

*cnb-1(ok276)* animals carry a 1,133 bp deletion, that eliminates portions of the *cnb-1* promoter region, as well as exons 1 and 2 including the transcriptional start and leads to a loss of CNB-1 protein (38). Wild-type iAChR clusters are located exclusively dorsally during L1 stage prior to remodeling (**Figure 2B,C**). The removal of these dorsal receptor clusters and emergence of new ventral iAChR clusters is normally completed by 22 hrs post-hatch (start of L2 stage). In *cnb-1(ok276)* mutants, we observed that iAChR clusters are exclusively localized to dorsal DD dendrites prior to remodeling, similar to wild type. However, the dorsal juvenile iAChR clusters in *cnb-1* mutants persisted significantly longer than wild type, throughout the L2 and L3 stages (**Figure 2B,C**), indicating a delay in their elimination. This conclusion was further supported by our quantification of dorsal receptor clusters at 24, 30 and 34 hrs after hatch where we noted a significant increase in the number of dorsal receptor clusters in *cnb-1* mutants compared to wild type (**Figure 2D,E**). Synapse elimination in *cnb-1(ok276)* mutants is ultimately completed by 40 hrs post-hatch (**Figure 2C**), a less severe phenotype compared with *dve-1* mutants where dorsal juvenile synapses persist into adulthood. This delay was not attributable to an overall delay in the development of *cnb-1* mutants, as we noted that *cnb-1* mutants progressed to L4 stage with a similar time course to wild type (**Figure S3**). In contrast to the elimination of dorsal iAChR clusters, ventral iAChR clusters appeared normally in *cnb-1* mutants (**Figure 2C**). These observations demonstrate that *cnb-1* is not required for the development of synaptic contacts onto DD GABAergic neurons, but plays a specialized role in directing the normal elimination of juvenile synapses during circuit remodeling. A potential limitation of the above findings is the reliance on stable expression of a multi-copy ACR-12::GFP transgene to identify post-synaptic sites. To ensure that our findings accurately reflected the dynamics of endogenous receptor clusters during the remodeling period, we performed a parallel analysis using cell-specific endogenous labeling of ACR-12 receptors by split-GFP (spGFP). Endogenously labeled wild-type *acr-12::spgfp* receptors in DD neurons remodeled over a similar time frame to our previous observations (**Figure S4**) and, importantly, the elimination of endogenously labeled juvenile *acr-12::spgfp* receptor clusters was similarly delayed by mutation of *cnb-1* (**Figure S4**). Together, our findings show that CNB-1 facilitates the progression of synapse elimination such that its loss prolongs the time required for synapse elimination to proceed to completion.

### CNB-1 is required in neurons during remodeling for synapse elimination to proceed normally

To better define the role of CNB-1, we sought to determine its spatiotemporal expression requirements in the control of synapse elimination. To address this question, we employed a strategy for conditional CNB-1 degradation using the auxin-inducible degron (AID) system (43, 44). Specifically, we used a strain where AID sequence is inserted into the *cnb-1* locus together with sequence encoding codon-optimized mScarlet [*cnb-1::AID::wrmScarlet*, *cnb-1(syb9567)*] and pursued auxin-dependent degradation of CNB-1 specifically in neurons by pan-neuronal expression of the plant F-box protein TIR1 (*rgef-1pr::TIR1::BFP::AID*, resi7)(**Figure 3A**).

**Figure 3.**
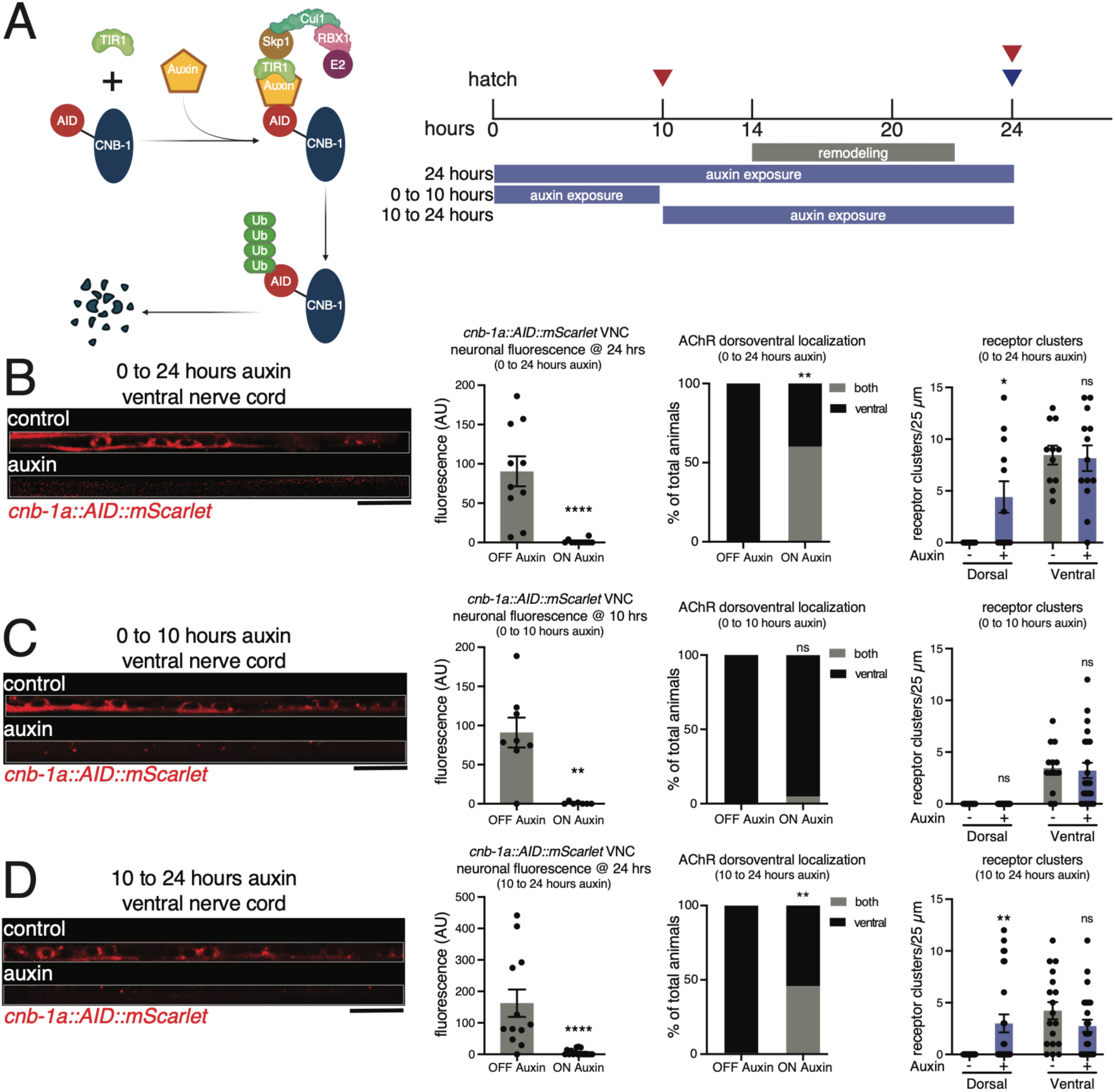
Neuronal CNB-1 acts primarily during remodeling to direct synapse elimination. (A) Left, cartoon schematic of auxin degron system indicating protein targeted (CNB-1) for degradation by the ubiquitin proteasome and additional components required for ubiquitination and degradation. TIR1 (Transport Inhibitor Response 1, green), plant F-box protein; AID (auxin inducible degron sequence, red); Skp-1 (S-phase kinase-associated protein 1, brown); Cul1 (cullin 1, teal), scaffolding protein; RBX1 (RING-box protein 1, pink); E2 (ubiquitin-conjugating enzyme, maroon); Ub (ubiquitin, dark green), regulatory protein for proteasome degradation. Right, experimental timeline of auxin exposure. Approximate time of remodeling (14-22 hours post-hatch, grey). Blue bars indicates duration of auxin exposure for the experiments in B-D below. Arrowheads indicate timepoints for imaging of CNB-1 protein (red) or acetylcholine receptors clusters (iAChR) (blue). (B-D) B, animals exposed to auxin continuously from hatch for 24 hours. C, animals exposed to auxin from hatch for 10 hours. D, animals exposed to auxin at 10 hours post hatch for 14 hours. Far left, representative images of ventral nerve cord CNB-1 expression (red) either in the absence of auxin (top) or following exposure to auxin for the durations indicated (bottom). Scale bar, 10 µm. (From L-R) Left, Quantification of *cnb-1a::AID::mScarlet* fluorescence intensity in the ventral nerve cord at 24 hours (B,D) or 10 hours (C) after hatch for the auxin exposure periods indicated. Bars indicate mean ± SEM. **p<0.01, ****p<0.0001, Two-tailed Mann Whitney test. Each point represents a single neuronal cell body. Middle, quantification of iAChR remodeling in DD neurons of *cnb-1a::AID::mScarlet* animals at 24 hours after hatch in the absence of auxin (OFF) or following exposure to auxin for the durations indicated. Percentages are calculated according to the distribution of iAChR clusters as dorsal and ventral (dark grey) or ventral only (black). **p<0.01, ns: not significant, Fisher’s exact test. Right, quantification of iAChR clusters in dorsal and ventral processes of DD neurons at 24 hours after hatch in the absence of auxin (grey) or following exposure to auxin (blue) for the durations indicated. iAChRs are partially retained in the dorsal nerve cord of L2 stage *cnb-1a::AID::mScarlet* animals exposed to auxin either for 24 hours from hatch (B) or for a period of 10-24 hours after hatch (D). Bars indicate mean ± SEM. *p<0.05, **p<0.01, ns: not significant, Two-tailed Mann Whitney test.

Consistent with our previous analysis of *cnb-1::SL2::gfp* animals, we observed broad expression of *cnb-1::AID::wrmScarlet* from hatch in the body wall muscles, intestine, hypodermis and throughout the nervous system, including the ventral nerve cord, in the absence of auxin. We also found that iAChRs of DD neurons remodeled normally in these animals in the absence of auxin, indicating normal CNB-1 function (**Figure 3**). We first asked if continuous 24 hr auxin treatment from hatch was sufficient to recapitulate the synapse elimination delay we observed in *cnb-1(ok276)* mutants (**Figure 3B**). Continuous auxin exposure for 24 hrs following hatch completely eliminated *cnb-1::AID::wrmScarlet* fluorescence in the ventral nerve cord of *cnb-1(syb9567)* animals, indicating complete CNB-1 degradation in neurons. In contrast, *cnb-1::AID::wrmScarlet* fluorescence appeared unaffected in other tissues, as expected for neuron-specific expression of TIR1 (**Figure S5**). While all control *cnb-1(syb9567)* animals completely remodeling by 24 hrs in the absence of auxin, roughly 50% of auxin-treated *cnb-1(syb9567)* animals retained dorsal iAChR clusters 24 hrs post-hatch, similar to *cnb-1(ok276)* deletion mutants (**Figure 3B**). In contrast, 24 hr auxin treatment had no effect on the emergence of ventral iAChR clusters in *cnb-1(syb9567)* animals.

We next sought to determine when CNB-1 was required for synapse elimination relative to the normal time window of remodeling. If CNB-1 is primarily required for the execution of synapse elimination, we might predict a stringent requirement for activity during the period of remodeling whereas an upstream role may be more consistent with a requirement prior to the time window over which synapse elimination normally occurs. To address this question, we treated *cnb-1(syb9567)* animals with auxin either prior to remodeling (0-10 hrs post-hatch) or throughout the remodeling period (10-24 hrs post-hatch) (**Figure 3C,D**). Importantly, we determined that auxin treatment for as short as 4 hrs was sufficient for complete CNB-1 degradation (**Figure S5**). Interestingly, nearly all animals exposed to auxin prior to the onset of remodeling (0-10 hrs) eliminated their dorsal iAChR clusters by 24 hrs, demonstrating that CNB-1 activity prior to the onset of remodeling is not critical for the removal of juvenile synapses (**Figure 3C**). In contrast, roughly 50% of animals treated with auxin during the remodeling time window (10-24 hrs) failed to eliminate their dorsal juvenile synapses by 24 hrs (**Figure 3D**). Taken together, our conditional degradation experiments implicate a primary requirement for CNB-1 action during the period of remodeling. In addition, our analysis suggests that CNB-1 levels recover sufficiently following the 0-10 hr auxin treatment to support proper elimination. Consistent with this interpretation, animals treated with auxin prior to the onset of remodeling (0-10 hr) recovered *cnb-1::AID::wrmScarlet* fluorescence in the ventral nerve cord to levels roughly 63% of age-matched untreated animals by 24 hrs post-hatch (**Figure S5**). Unsurprisingly, degradation of CNB-1 over either period had no effect on the emergence of ventral iAChR clusters (**Figure 3C,D**). Our spatiotemporal analysis indicates neuronal CNB-1 activity during the time window of remodeling is critical for the normal elimination of juvenile iAChR clusters from GABAergic DD motor neurons.

### Choreographed neuronal CNB-1 and DVE-1 activity promotes proper synapse elimination

Our expression and conditional degradation analyses support a model where DVE-1 regulation of *cnb-1* levels in GABAergic neurons is important for the normal progression of juvenile synapse elimination during remodeling. This led us to ask whether the requirement for DVE-1 primarily occurs prior to remodeling, or if there is a continuous requirement for DVE-1 throughout the period of remodeling. To tease apart the temporal requirements for DVE-1 versus CNB-1 in juvenile synapse elimination, we employed a similar approach as above, using previously characterized *dve-1::AID::wrmScarlet* animals in combination with neuron-specific expression of TIR1 (27). Continuous auxin exposure from hatch for 24 hrs produced a striking reduction in mScarlet fluorescence in the GABAergic neurons of *dve-1::AID::wrmScarlet* animals compared to untreated controls (**Figure 4B**). Consistent with prior work (27), DVE-1 depletion (0-24 hrs) also produced a striking disruption of synapse elimination. Specifically, we found that approximately 50% of auxin treated (0-24 hrs) *dve-1::AID::wrmScarlet* animals failed to remove juvenile dorsal iAChR clusters by 24 hrs.

**Figure 4.**
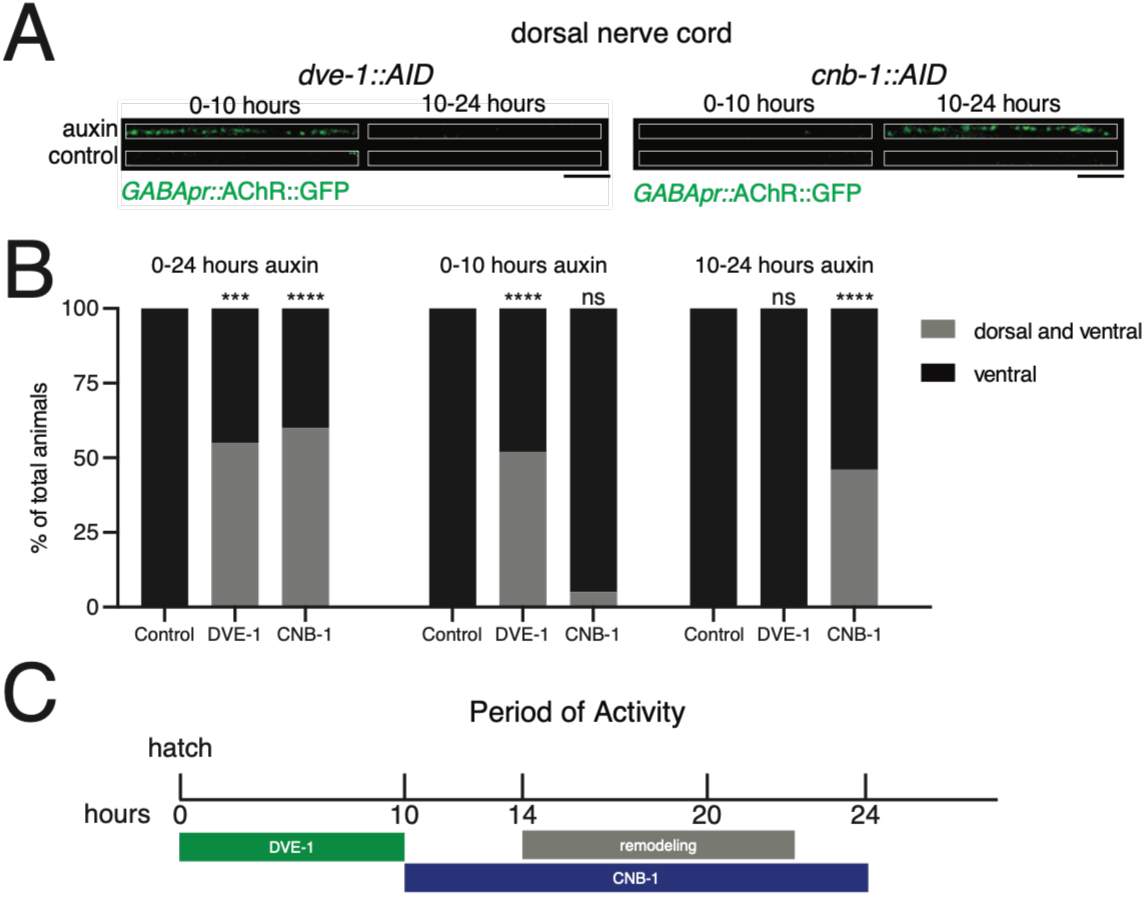
CNB-1 and DVE-1 are required during distinct phases of circuit development. (A) Representative images of dorsal iAChR clusters for *dve-1::AID* and *cnb-1::AID* animals, following auxin exposure from hatch to 10 hours post-hatch (far left, center right) and 10 to 24 hours post-hatch (center left, far right). Scale bar, 5 µm. (B) Quantification of iAChR remodeling in DD neurons of L2 stage (24 hours) *dve-1::AID::mScarlet* and *cnb-1a::AID::mScarlet* animals exposed to auxin for the durations indicated. Percentages are calculated according to the distribution of iAChR clusters as dorsal and ventral (dark grey) or ventral only (black). ***p<0.001, **** p< 0.0001, ns-not significant, Fisher’s exact test. (C) Timeline indicating primary phases of DVE-1 and CNB-1 activity during remodeling. Bars indicate period of activity of DVE-1 (green) and CNB-1 (blue) in neurons to regulate synapse elimination during remodeling (grey). DVE-1 is primarily required prior to the initiation of remodeling for successful juvenile synapse elimination, while CNB-1 is primarily required during the period of remodeling.

We next asked whether DVE-1 activity is primarily required prior to the start of the remodeling period or during the execution phase of the remodeling program. To distinguish between these possibilities, we performed a similar analysis to that performed previously for CNB-1. Specifically, we treated *dve-1::AID::wrmScarlet* animals with auxin either prior to (0-10 hrs post-hatch) or throughout (10-24 hrs post-hatch) the time window of remodeling (**Figure 4A,B**). We found that roughly 50% of *dve-1::AID::wrmScarlet* animals exposed to auxin prior to the onset of remodeling (0-10 hrs) failed to eliminate their dorsal iAChR clusters by 24 hrs. In contrast, nearly all of the animals treated with auxin during the normal time window of remodeling (10-24 hrs) properly eliminated their dorsal juvenile iAChR clusters by 24 hrs (**Figures 4, S6**). As expected, degradation of DVE-1 over either period did not alter the emergence of ventral iAChR clusters (**Figure S6**). Our analysis suggests distinct periods of activity for CNB-1 and DVE-1, where DVE-1 is primarily required prior to the onset of remodeling, while CNB-1 is primarily required during the period of remodeling (**Figure 4C**). These observations are consistent with a model where DVE-1 is required prior to remodeling to promote *cnb-1* expression in DD neurons, while CNB-1 is required for the synapse elimination process itself.

### Specific *cnb-1* expression in GABAergic neurons is sufficient to promote synapse elimination

Our findings for neuron-specific CNB-1 degradation coupled with the restricted expression of DVE-1 to GABA neurons in the ventral nerve cord (27) suggest that CNB-1 acts cell autonomously in GABAergic DD neurons to govern synapse elimination. We sought to test this possibility directly in cell-specific rescue experiments (**Figure 5**). Expression of a wild type *cnb-1* rescuing transgene using the *cnb-1* promoter region (∼2.5 kb) significantly increased the percentage of animals that completed remodeling by 24 hrs from 45% for *cnb-1(ok276)* mutants to 80% in the rescue strain (**Figure 5A,B**). Similarly, with GABA neuron-specific expression of wild type *cnb-1* in *cnb-1(ok276)* mutants, approximately 75% of animals completed remodeling by 24 hrs (**Figure 5A,B**). In contrast, specific expression of wild type *cnb-1* in cholinergic motor neurons of *cnb-1(ok276)* animals did not provide a significant increase, with roughly 50% of animals completing remodeling by 24 hrs (**Figure 5A,B**). We observed a similar trend when quantifying the number of lingering juvenile dorsal iAChR clusters. The average number of lingering juvenile dorsal receptor clusters was significantly reduced when wild type *cnb-1* was expressed using either the native *cnb-1* promoter region or with specific expression in GABA neurons (**Figure 5C**). In contrast, the average number of lingering receptor clusters was unchanged with specific expression of wild type *cnb-1* in cholinergic motor neurons of *cnb-1(ok276)* mutants (**Figure 5C**). Together, our rescue analysis indicates that CNB-1 functions cell autonomously in GABAergic neurons to regulate DD neuron synapse elimination.

**Figure 5.**
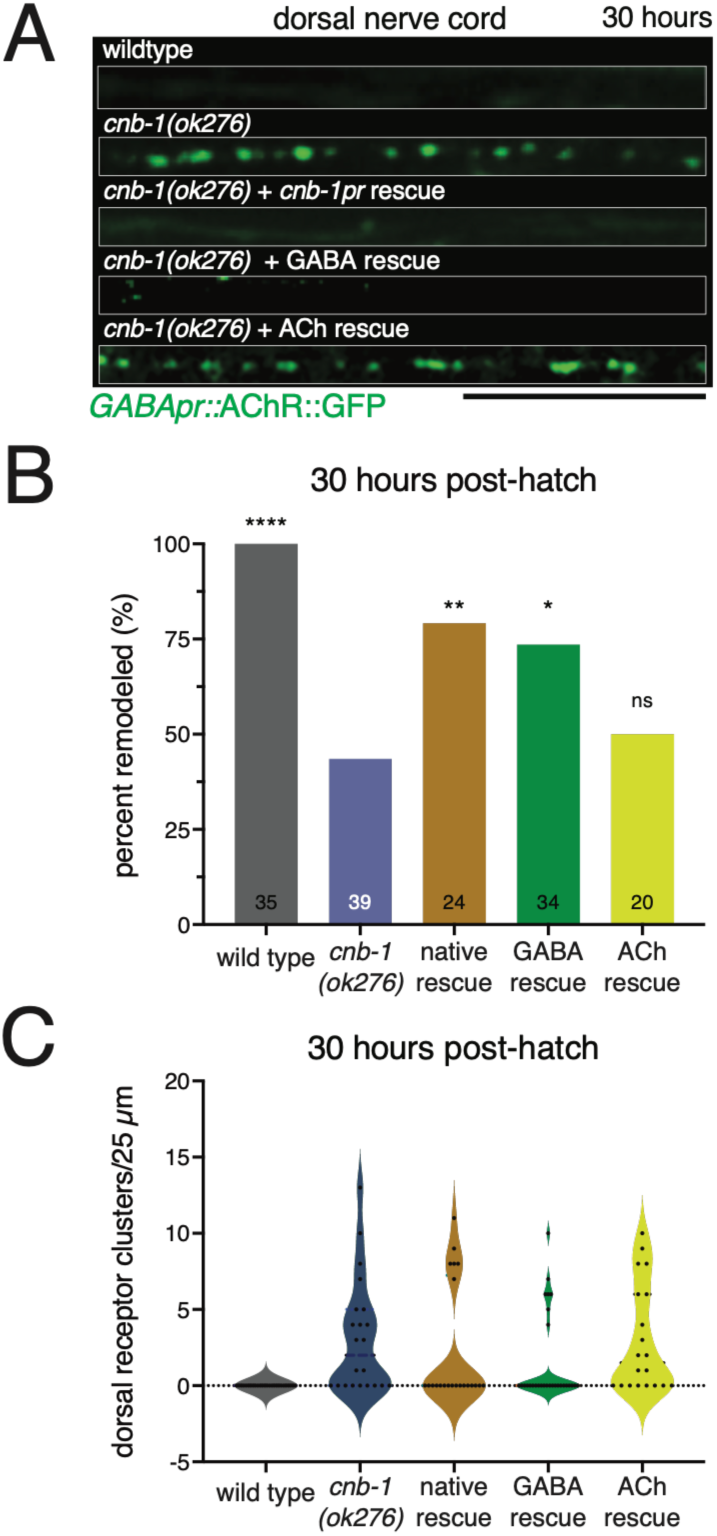
CNB-1 acts cell autonomously in GABA neurons to govern synapse elimination. (A) Representative images of dorsal nerve cord iAChR clusters for L3 stage (30 hr) wild type, *cnb-1(ok276)* mutants, or with expression of wild type *cnb-1* in *cnb-1(ok276)* mutants under the control of a *cnb-1pr* (2500 bp), *unc-47pr* (GABA rescue), or *unc-17betapr* (ACh rescue). Scale bar, 10 µm. (B) Quantification of iAChR remodeling in the DD neurons of L3 stage (30 hr) wild type (grey), *cnb-1* mutants (blue), native rescue (*cnb-1pr*, tan), GABA rescue (green) and ACh rescue (yellow) animals. Percentages are calculated according to the distribution of animals where dorsal iAChRs have been completely removed. *p<0.05, **p<0.01, **** p<0.0001, ns: not significant, Fisher’s exact test. (C) Quantification of iAChR clusters in the dorsal processes of DD neurons for L3 (30 hours) stage wild type (grey), *cnb-1 (ok276)* mutants (blue), native rescue (tan), GABA rescue (green) and ACh rescue (yellow) animals. Each data point represents a single animal. WT, n =26; *cnb-1* mutants, n = 22; native rescue, n = 22; GABA rescue, n = 29; ACh rescue, n = 20.

### Forced *cnb-1* expression in GABA motor neurons partially restores synapse elimination

Our analysis suggests that DVE-1 regulation of *cnb-1* expression in GABA neurons is important for synapse elimination to progress normally. To provide additional evidence for this model, we asked whether forced expression of *cnb-1* in GABAergic neurons (*unc-47pr*) of *dve-1* mutants is sufficient to reverse the impairments in synapse elimination we had observed. Importantly, we previously showed that DVE-1 is not required for *unc-47* expression (27). Forced expression of wild type *cnb-1* (*cnb-1OE*) in the GABA neurons of *dve-1(uf171)* mutants significantly reduced iAChR cluster fluorescence in the L4 stage dorsal nerve cord compared to control *dve-1(uf171)* mutants (**Figure 6A,B**), indicating a partial restoration of synapse elimination. We previously found that *dve-1* affects the removal of both pre- and post-synaptic machinery. We were therefore curious if overexpression of *cnb-1* in GABA neurons was also sufficient to restore the removal of synaptic vesicles from remodeling presynaptic cholinergic neurons. To address this question, we expressed a synaptic vesicle marker, GFP-tagged synaptobrevin (SNB-1::GFP), in cholinergic neurons of L4 stage *dve-1(uf171)*;*cnb-1OE* animals. We found the fluorescence intensity of synaptic vesicle assemblies in dorsal cholinergic axons was increased in *dve-1(uf171)* mutants, consistent with prior observations; however, fluorescence was markedly attenuated in *dve-1(uf171);cnb-1OE* animals (**Figure S7**). Owing to its profound effects on circuit remodeling, mutation of *dve-1* alters the balance of signaling onto body wall muscles and alters locomotion. To explore whether overexpression of *cnb-1* in GABA neurons may also reverse functional deficits in *dve-1* mutants, we quantified animal movement in the presence of the acetylcholine esterase inhibitor aldicarb. When exposed to 1 mM aldicarb, approximately 50% of wild type animals typically paralyze within 1 hr due to increased cholinergic activation of muscles. L4 stage *dve-1(uf171)* mutants are hypersensitive to the paralyzing effects of aldicarb, with about 80% of animals becoming paralyzed within 1 hr (**Figure S7C**). Forced expression of *cnb-1* in GABAergic neurons of *dve-1* mutants partially reversed this hypersensitivity to aldicarb, with approximately 55% of *dve-1;cnb-1OE* animals paralyzing by the 1 hr timepoint (**Figure S7C**). These results indicate that forced expression of *cnb-1* in GABAergic neurons is sufficient to partially reverse functional alterations arising from a failure of synapse elimination in *dve-1* mutants. Together, our results show that increased expression of CNB-1 in the GABAergic of *dve-1* mutants can reverse many of the circuit disruptions associated with deficits in synapse elimination. The partial effects we observed, paired with the less severe synapse elimination phenotype of *cnb-1* mutants compared with *dve-1* (delay in *cnb-1* vs. complete loss in *dve-1)*, supports the idea that CNB-1 is an important component of a larger synapse elimination program governed by the actions of DVE-1.

**Figure 6.**
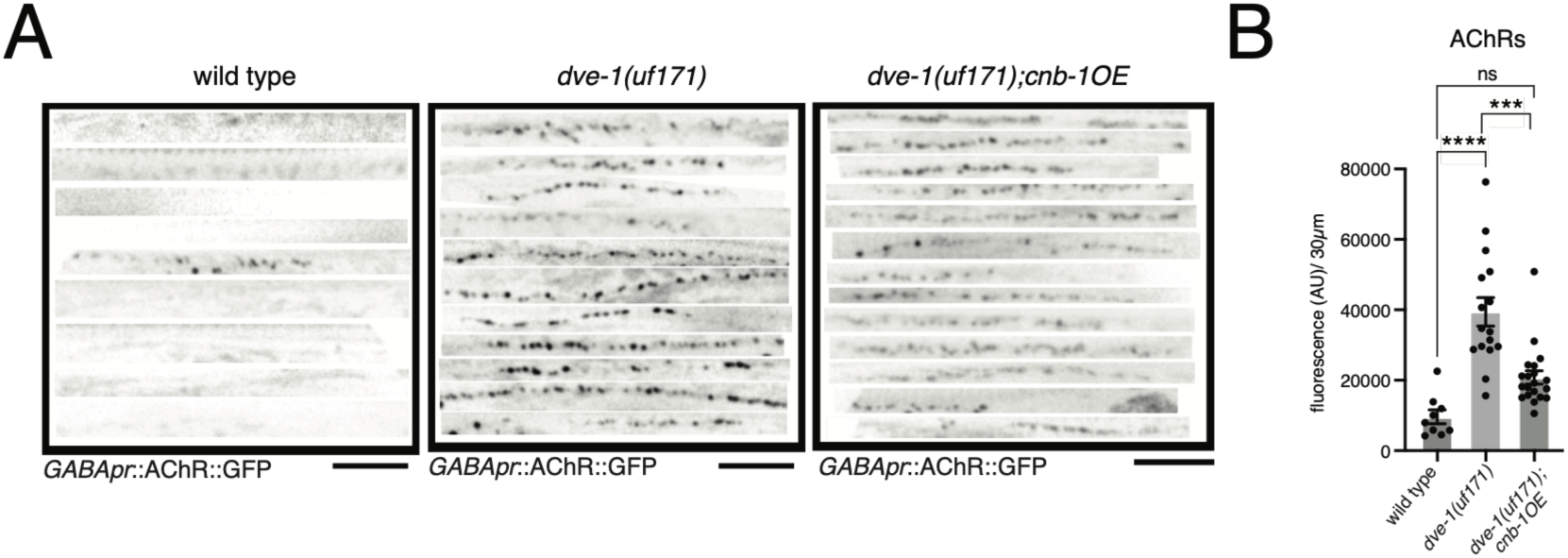
Forced expression of *cnb-1* in GABAergic neurons of *dve-1* mutants is sufficient for partial restoration of iAChR elimination. (A) Fluorescent images of iAChRs in the dorsal nerve cord of L4 stage wild type, *dve-1(uf171)* mutant and *dve-1(uf171);cnb-1(OE)* animals. Images on each line are from different animals. *cnb-1(OE)* indicates transgenic expression of *unc-47pr::cnb-1* from a multi-copy array. Scale bar, 5 µm. (B) Scatterplot of fluorescence intensity of iAChR per 30 µm in the dorsal nerve cord of DD motor neurons of L4 stage wild type, *dve-1(uf171)* mutant and *dve-1(uf171);cnb-1(OE)* animals. CNB-1 OE partially restores removal of iAChRs in *dve-1* mutants. Each data point indicates a single animal. WT, n = 9; *dve-1* mutants, n = 16; *dve-1;cnb-1OE* mutants, n = 20. Bars indicate mean ± SEM. ***p<0.001, ****p<0.0001, ns: not significant, ANOVA with Dunnett’s multiple comparisons test.

### CNB-1 promotes synapse elimination independently of the Calcineurin phosphatase catalytic subunit TAX-6

Calcineurin B/*cnb-1* is most well-characterized as the obligate regulatory subunit of the Calcineurin phosphatase complex that has been implicated in many aspects of synapse function (34–37, 45). Prior studies of Calcineurin phosphatase activity have shown that the Calcineurin A catalytic subunit and the Calcineurin B regulatory subunit are similarly required for phosphatase activity and loss of either subunit typically produces equivalent deficits (38, 39, 46–49). To evaluate whether the requirement for CNB-1 in synapse elimination reflects a requirement for Calcineurin phosphatase activity, we investigated the remodeling of iAChR clusters in the GABAergic neurons of an available strain carrying a deletion mutation in the *tax-6*/Calcineurin A gene that encodes the catalytic subunit of the Calcineurin phosphatase. *tax-6(ok2065)* animals carry a 1069 bp deletion that eliminates roughly 62% of the catalytic/phosphatase domain and is predicted to be a null (47, 48, 50). Surprisingly, we found that dorsal iAChR clusters are fully eliminated by 24 hrs post-hatch in *tax-6(ok2065)* mutants, similar to wild type, and in contrast to *cnb-1* mutants where juvenile dorsal AChR clusters persist as late as 40 hrs post-hatch (**Figure 7A-D**). Synapse elimination is delayed in *cnb-1;tax-6* double mutants to a similar extent as observed for *cnb-1(ok276)* single mutants. These findings raise the intriguing possibility that CNB-1 operates independently of TAX-6 in synapse elimination. Our quantification of receptor clusters further supports this conclusion. *cnb-1(ok276)* single mutants and *cnb-1;tax-6* double mutants each have approximately 4-5 lingering juvenile dorsal iAChR clusters per 25 µm at 30 hrs post-hatch; in contrast, *tax-6(ok2065)* single mutants completely remove all dorsal juvenile iAChR clusters by 24 hrs (**Figure 7C,D**). Our double mutant analysis shows that the synapse elimination delay associated with a loss of *cnb-1* does not arise due to aberrant TAX-6 function in the absence of CNB-1. Additionally, our findings argue against any structural requirement for the holoenzyme complex in synapse elimination, as loss of Calcineurin A does not produce a delay. Together, our genetic analysis supports a model where CNB-1 governs the elimination of dorsal iAChR clusters on GABAergic DD motor neurons independently of its canonical role as a regulatory subunit of the Calcineurin phosphatase complex.

**Figure 7.**
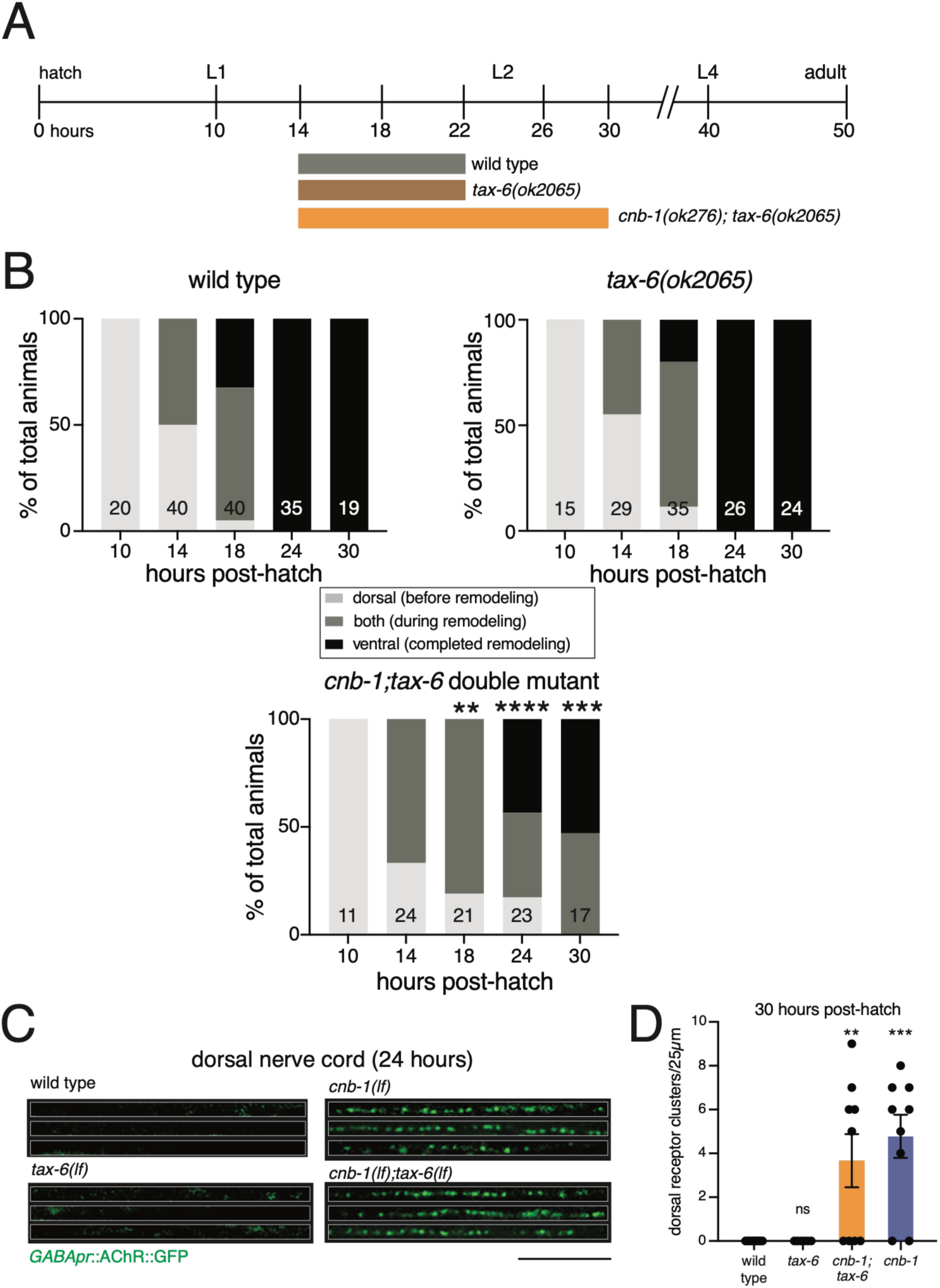
CNB-1 governs synapse elimination independently of TAX-6/Calcineurin A. (A) Timeline of remodeling. Approximate timing of transitions between larval stages and to adulthood are indicated. Bars indicate the approximate duration of DD synaptic remodeling for wild type (grey), *tax-6(ok2065)* mutants (brown) and *cnb-1;tax-6* double mutants (orange). Elimination of dorsal cord iAChR clusters is delayed in *cnb-1;tax-6* double mutants. (B) Quantification of iAChR remodeling in DD neurons of wild type (top left), *tax-6(ok2065)* mutants (top right) and *cnb-1*;*tax-6* double mutants (bottom). Percentages are calculated according to the distribution of iAChR clusters as dorsal only (light grey), dorsal and ventral (dark grey), or ventral only (black). **p<0.01, ***p<0.001, ****p< 0.0001, Fisher’s exact test. (C) Representative images of dorsal nerve cord iAChR clusters for L2 stage (24 hours) wild type, *cnb-1(lf)*, *tax-6(lf)* and *cnb-1;tax-6* double mutants. Scale bar, 10 µm. (D) Quantification of iAChR clusters in the dorsal processes of DD neurons for L3 stage (30 hours) wild type (grey), *tax-6(ok2065)* mutants (brown), *cnb-1;tax-6* double mutants (orange) and *cnb-1(ok276)* (blue). iAChRs are not properly eliminated from the dorsal nerve cord of L3 stage *cnb-1;tax-6* double and *cnb-1* mutants. Bars indicate mean ± SEM. **p<0.01, ***p<0.001, ns-not significant, two-tailed Mann Whitney test.

## DISCUSSION

We investigated molecular mechanisms of synapse elimination during developmental circuit remodeling using the stereotyped synaptic rearrangements observed in the GABAergic motor circuit of *C. elegans* as a model. The developmental redistribution of synaptic connections in these neurons occurs without obvious alterations to neuronal morphology and does not appear to involve phagocytosis by glial cells. This system is therefore well-positioned for the investigation of neuron-intrinsic events that govern circuit remodeling. We show that the Calcineurin B/CNB-1 subunit is important for the progression of synapse elimination during remodeling. We find that the expression of *cnb-1* in GABA neurons is increased prior to remodeling by the actions of the SATB family member DVE-1. Deletion of *cnb-1* significantly delays the completion of juvenile synapse elimination and forced expression of *cnb-1* in GABAergic neurons of *dve-1* mutants is sufficient to reinstate synapse elimination. Temporally controlled depletion experiments show that neuronal CNB-1 is primarily required during the normal time window of active remodeling, while the transcriptional regulator DVE-1 is primarily required prior to the onset of remodeling. Finally, we show that Calcineurin B/CNB-1 operates independently of TAX-6/Calcineurin A during synapse elimination, suggesting CNB-1 acts to facilitate remodeling independently of Calcineurin phosphatase actions. Previous studies have provided evidence for potential alternate functions of Calcineurin B in other cellular contexts (51–53); our work suggests that Calcineurin B also has important non-canonical actions in neurodevelopment.

### DVE-1 governs *cnb-1* expression in GABA neurons to direct the elimination of juvenile synaptic inputs

Our ChIP-seq analysis and subsequent genetic studies identified *cnb-1* as a putative target of DVE-1. Deletion of three short regions of the *cnb-1* promoter that are highly conserved between *C. elegans* and closely related *C. briggsae* reduced, but did not eliminate, *cnb-1* expression in GABAergic DD neurons. While mutation of *dve-1* reduced both endogenous *cnb-1* expression and the expression of a control transgenic *cnb-1* transcriptional reporter in GABAergic DD neurons, it did not further reduce expression of a reporter lacking these conserved promoter sequences. We interpret these findings to indicate that DVE-1 promotes *cnb-1* expression in GABAergic neurons (and perhaps in other DVE-1-expressing cell types) through binding to elements in the *cnb-1* promoter, but is not required for basal levels of *cnb-1* expression. As *cnb-1* is ubiquitously expressed, we propose that parallel mechanisms operating independently of DVE-1 govern basal *cnb-1* expression levels in GABAergic motor neurons and are active in other cell types. In support of this interpretation, we found that *cnb-1* expression is unaffected by *dve-1* mutation in neuron classes that do not express *dve-1*. Notably, reduced *cnb-1* expression in GABAergic neurons of *dve-1* mutants was solely apparent at L1 stage prior to the onset of remodeling, and not at later developmental stages, suggesting *cnb-1* expression is more strongly dependent on DVE-1 prior to the onset of remodeling. Consistent with this observation, our experiments employing temporally controlled DVE-1 degradation pointed to a primary requirement for DVE-1 at L1 stage prior to the onset of remodeling for synapse elimination to proceed.

Using temporally controlled depletion of neuronal DVE-1 and CNB-1 during defined developmental time windows, we found that CNB-1 degradation immediately prior to and during remodeling produced a striking delay in synapse elimination while degradation in early L1 stage had no discernible effect. In contrast, DVE-1 degradation during the remodeling window did not have an effect, while degradation at L1 stage significantly delayed synapse elimination. These findings support a model where DVE-1 is primarily active prior to the period of remodeling to promote *cnb-1* expression in support of synapse elimination.

### CNB-1 is a component of a broader DVE-1-regulated transcriptional program for synapse elimination in GABAergic neurons

Pan-neuronal depletion of CNB-1 using the auxin-inducible degron approach recapitulated the synapse elimination defects of *cnb-1* deletion mutants, indicating a neuronal requirement for CNB-1. *cnb-1* is expressed ubiquitously throughout the nervous system, including in all neuron classes of the ventral nerve cord (29, 39, 54), while *dve-1* expression in the ventral nerve cord is limited to GABAergic neurons (27). This expression information, coupled with our observation that mutation of *dve-1* decreases *cnb-1* expression in GABA neurons, but not other neuron classes in the ventral nerve cord, led us to hypothesize that DVE-1 controls synapse elimination at least in part through cell autonomous control of *cnb-1* expression in GABA neurons. Our findings that cell-specific expression of a rescuing *cnb-1* transgene in GABAergic neurons significantly improved synapse elimination in *cnb-1* mutants provide further support for cell autonomous actions of CNB-1 in GABA neurons. Notably, rescue using either a 2.5 kb *cnb-1* promoter fragment or a GABA neuron specific promoter offered significant, but partial, rescue of synapse elimination. This partial rescue may be due to variable expression of the rescuing array or may indicate that additional regulatory information is required to recapitulate the native expression of *cnb-1* in GABA neurons.

Juvenile cholinergic synaptic inputs to GABAergic neurons persist into adulthood in *dve-1* mutants (27). We demonstrate here that mutation of the DVE-1-regulated *cnb-1* gene also impairs synapse elimination, but the effects are less severe than observed for *dve-1* mutants. We found that synapse elimination is strikingly delayed in *cnb-1* mutants, but proceeds to completion by approximately 40 hrs after hatch. Together, these findings argue that parallel DVE-1-dependent mechanisms for synapse removal persist in the absence of *cnb-1*. In support of this idea, we found that forced expression of a rescuing multi-copy *cnb-1* transgene in the GABAergic neurons of *dve-1(uf171)* mutants partially restores the synapse elimination program.

Forced *cnb-1* expression in GABAergic neurons of *dve-1* mutants decreased the severity of the synapse elimination defects, but was insufficient to completely restore normal synapse elimination. Thus, CNB-1 appears to be one of multiple DVE-1 effectors that act at least partially independently to direct the elimination of juvenile synaptic inputs to GABAergic neurons. Conversely, *cnb-1* does not appear to be required for the emergence of *de novo* ventral postsynaptic receptor clusters. This finding is consistent with our previous analysis of *dve-1* mutants (27) and demonstrates that the formation of new ventral synaptic inputs during circuit remodeling is not reliant upon the successful elimination of juvenile dorsal synaptic inputs.

### CNB-1 promotes synapse elimination independently of Calcineurin phosphatase activity

Calcineurin B (CnB) is most well-characterized as a regulatory subunit of the serine/threonine phosphatase Calcineurin (CaN). CaN phosphatase activity has been implicated previously in various synapse-related functions, including the pruning of neuromuscular synapses and the endocytosis of ionotropic glutamate receptors (34–36, 45, 55). CnB tightly associates with the catalytic A subunit (CnA) in the presence or absence of Ca^2+^ to form the Calcineurin phosphatase complex (49). The CnB protein includes four Ca^2+^-binding EF-hand domains. Ca^2+^ binding to both the B subunit and calmodulin stimulates synergistic activation of the CaN phosphatase, which is very low in the absence of either CnB or CAM (49, 56, 57).

The *C. elegans* CnB/CNB-1 subunit shares nearly 80% identity with the human CnB subunit (39). Prior studies in *C. elegans* have found that a loss of either Calcineurin B/*cnb-1* or Calcineurin A/*tax-6* lead to equivalent deficits across a variety of parameters, including spontaneous reversals during movement (48), body size (29, 38), sensory processing (47), among others (39), consistent with a requirement for the CaN holoenzyme complex in these cellular functions. In particular, a recent study showed that the developmental remodeling of GABAergic presynaptic sites requires CnA/TAX-6 through a mechanism that involves activity-dependent bulk endocytosis (15). In contrast, we found that a deletion in the *tax-6* gene does not disrupt the elimination of DD synaptic inputs from GABAergic neurons, while *cnb-1* single mutants and *cnb-1;tax-6* double mutants share similar impairments in synapse elimination. These results provide genetic evidence that the CaN phosphatase complex is not required for the elimination of juvenile synaptic inputs and suggest that CNB-1 instead promotes synapse elimination through a CaN-independent mechanism. How might CNB-1 participate in presynaptic remodeling of GABAergic neurons through CaN phosphatase activity, while promoting the elimination of synaptic inputs to GABAergic neurons independently of CaN phosphatase activity? One interesting possibility would be that DVE-stimulated increases in *cnb-1* expression are responsible for the CaN-independent functions of CNB-1 in the developmental elimination of synaptic inputs to GABAergic neurons, while basal levels of *cnb-1* expression are sufficient to support CaN phosphatase signaling and presynaptic remodeling. In this scenario, increased CNB-1 expression at the onset of the remodeling period would allow for the association of CNB-1 with alternate binding partners important for synapse elimination. Prior work in non-neuronal cells has provided evidence for interactions between CnB and a variety of candidate proteins, including mitochondrial and proteasomal proteins, as well as tubulin (51–53). In addition, prior work from our lab has shown that mutation of *unc-68(e540)*, a *C. elegans* ryanodine receptor and intracellular calcium release channel, delays DD synapse elimination (27). An increase in intracellular calcium may therefore elicit a Ca^2+^-dependent interaction between CNB-1 and other cellular effectors of synapse elimination. Additional work will be required to test this model and more completely define the CNB-1 mechanism of action in synapse elimination.

In conclusion, our studies identify CnB/CNB-1 as key factor in a neuron-intrinsic program for the developmental elimination of juvenile synaptic connections in *C. elegans* GABAergic DD motor neurons. We postulate that increased expression of *cnb-1* in DD neurons is triggered by the actions of the transcriptional regulator DVE-1 which is also critical for synapse elimination during remodeling. Our findings indicate that CNB-1 affects synapse elimination independently of its canonical functional as the regulatory subunit of the CaN phosphatase complex. Given the widespread evidence for CaN involvement in various aspects of synapse development and function, it will be of interest to determine the extent to which some of these may also involve phosphatase-independent functions of Calcineurin B.

## MATERIALS AND METHODS

### Strains and Genetics

All strains are derivatives of the N2 Bristol strain (wildtype) and maintained under standard conditions at 20°C-25°C on nematode growth media plates (NGM) seeded with *E. coli* strain OP50. Some strains were provided by the CGC, which is funded by NIH Office of Research Infrastructure Programs (P40 OD010440). Transgenic strains were generated by microinjection of plasmids or PCR products into the gonad of young hermaphrodites (58). Integrated lines were produced by X-ray irradiation or UV-integration and outcrossed to wildtype/N2 Bristol. The strains used in this work are listed in supplemental file 1.

### Molecular Biology

Plasmids were constructed using two-slot Gateway Cloning system (Invitrogen) and/or Gibson Assembly (New England Biolabs). Some are confirmed by restriction digest and/or sequencing as appropriate. All plasmids and primers used in this work are listed in supplemental files 2 and 3, respectively.

The *cnb-1pr::GFP* transcriptional reporter (pKA94) was generated by amplification of the *cnb-1* promoter region (2.5 kb) from genomic DNA and ligation into pENTR-D-TOPO to generate pENTR-84. pENTR-84 was then recombined with pDest-94 (GFP) to generate pKA94 and injected at 50 ng/µl.

The *Δcnb-1pr::GFP* reporter was generated by SaII-HF/MscI ligation of a 1 kb gBlock (IDT) containing a modified *cnb-1* promoter carrying 3 sequence deletions into pENTR-84 to generate pENTR-91. pENTR-91 was then recombined with pDest-94 (GFP) to generate pKA117 (*Δcnb-1pr::*GFP) and injected at 50 ng/ul. The *Δcnb-1* promoter lacks 3 conserved putative regulatory regions spanning 269-315 bp, 448-502 bp, and 563-593 bp upstream of the *cnb-1* start.

For *cnb-1* rescuing constructs, the *cnb-1* gene including 3’UTR was amplified from genomic DNA and ligated into pDest-16 to create pDest-335. pDest-335 was recombined with pENTR-*unc-47* to generate pKA98 (*unc-47pr*::CNB-1), pENTR-F25B3.3 to generate pKA101 (F25B3.3pr::CNB-1), and pENTR-*unc-17beta* to generate pKA107(*unc-17betapr::*CNB-1). All *cnb-1* rescue constructs were injected at 50 ng/µl. KA98 was injected at 50 ng/µl for forced expression.

### Larval harvesting and RNA extraction

Gravid adult hermaphrodites were treated with NaOH-buffered bleach. Embryos were allowed to hatch overnight in M9 buffer at 20°C and then moved to a fresh NGM plate seeded with OP50 for 4 hrs (L1) or ∼30 hrs (L4). Approximately 500 µL packed synchronized L1 larvae were picked into M9 buffer, washed three times and flash frozen in liquid nitrogen. Animals were lysed in 10% SDS, β-ME, 0.5M EDTA, 1M Tris-HCl pH 7.5, 20 mg/ml Proteinase K. Total RNA was extracted with RNA-extraction kit (Zymo). RNA concentration was determined using a Nanodrop 2000C spectrophotometer (Thermo SCIENTIFIC). Samples were frozen using liquid nitrogen and stored at -80°C.

### Staging time course for DD remodeling

The timing of DD remodeling was analyzed in synchronized animals using IZ3592 or IZ4369 as the wild-type strains. Freshly hatched larvae were transferred to seeded OP50 plates in 30 minute intervals and kept at 25°C (timepoint 0). Remodeling time course analysis was performed using three defined stages of iAChRs localization: exclusively dorsal iAChRs, both dorsal and ventral iAChRs, and exclusively ventral iAChRs. Animals with iAChRs along the dorsal side of the animal at 24 hours or later were categorized as failing to complete remodeling.

### Confocal Imaging and analysis

Unless noted otherwise, all strains were immobilized with sodium azide (0.3 M) on either 2% or 5% agarose pads. All confocal imaging was performed using a Yokogawa CSU-10 spinning disk confocal on an Olympus BX51WI microscope equipped with EM-CCD camera (Hamamatsu, C9100-13) and a 100x oil immersion objective. The imaging parameters were as follows: for 488 nm (GFP), laser power: 80%, exposure time: 400 ms, gain: 100. For 561 nm (mCherry), laser power: 10%, 40% or 60%, exposure time: 350 ms, gain: 100. iAChR clusters were scored from maximal projections of z-stacks (0.3 µm slices) using FIJI ImageJ software (Schindelin et al., 2012). Analysis of synapse number/fluorescence intensity was performed using defined threshold values acquired from control experiments for each fluorescent marker. Background fluorescence was subtracted for each image based on measurements of average fluorescence intensity from a region outside the ROI.

Every ROI was normalized to a length of either. Quantification of the number of puncta within an ROI had a standardized threshold across all samples on that day, and the analyze particles function of ImageJ was used to quantify any particle greater then 4 pixel^2^. Quantification of fluorescence intensity was defined as the raw integrated fluorescence within the ROI. For imaging and quantification of iAChRs (*flp-13pr::ACR-12::GFP*) strains IZ3592 (*ufIs126*) and IZ4369 (*ufIs231*) were used as the wild type controls. For imaging and quantification of the presynapse the strain IZ3227 *ufEx1319* (*acr-5pr::snb-1::GFP*). For quantification of the DD neuron synapses the ROI was defined as either the ventral region posterior to the DD1 soma or DD2 soma, or the opposing dorsal region. Statistical analysis for all synaptic analysis between two groups utilized a student’s t-test; analysis of comparison between multiple groups utilized an ANOVA with Dunnett’s multiple comparisons test. In the plots showing percentage of animals (iAChRs dorsal, ventral or both) and number of iAChR clusters per 25 µm, bars indicate mean ± SEM. All plots are generated using GraphPad Prism (version 10.2.3).

CNB-1::SL2::GFP was measured in L1 stage DD cell bodies using the strain IZ4858 *syb9585* (CNB-1 CRISPR-Cas9-mediated splice-linked GFP insertion);*ufIs128*(*unc-47pr::mCherry*). ROIs were determined by expression of the cell-body localized mCherry signal. Within the ROI a segmented line was drawn through the cell body and an intensity profile was created for each nucleus. Fluorescence intensity values for CNB-1::SL2::GFP were quantified for cell bodies at the peak (roughly 0.5 µm). At least 2 DD cell bodies per animal were analyzed. Two-tailed Mann-Whitney test was used for statistical analysis. For analysis of *dve-1* mutants (IZ4859), an ROI was selected as described above for the wild type. The same fluorescent quantification was used for analysis of *cnb-1pr::GFP* in L1 stage DD cell bodies using the strain IZ4231 *ufEx1797* (*cnb-1pr::GFP;unc-47pr::NLS::mCherry*) as the wild type control. For analysis of dve-1 mutants (IZ4291), an ROI was selected as described above.

*cnb-1a::AID::mScarlet* was measured in L1 and L2 stage DD cell bodies and ventral nerve cord using the strain IZ4728 *syb9567* (CRISPR/Cas9-mediated *AID::mScarlet* insertion);*resi7(rgef-1pr::TIR1)* as the wild type control. ROIs were defined by a segmented line drawn to outline the cell bodies and ventral nerve cord, and an intensity profile was created for each animal. Two-tailed Mann-Whitney test was used for statistical analysis. The same fluorescent quantification was used for analysis of *dve-1::AID::mScarlet* in L1 and L2 stage DD cell bodies and ventral nerve cord using the strain IZ4571 *syb7515* (CRISPR/Cas9-mediated *AID::mScarlet* insertion);*resi7(rgef-1pr::TIR1)* as the wild type control.

### Auxin Inducible Degron time course

CRISPR-engineered *cnb-1a::AID::mScarlet* and *dve-1::AID::mScarlet* strains were used for temporally controlled CNB-1 and DVE-1 depletion, respectively. 4 mM K-NAA was diluted in OP50 and spread on 60 mm NGM plates. Control plates were made by spreading the same volume of OP50 diluted with M9. Worms were hatched synchronously on NGM plates at 25°C and then moved to either control or auxin plates: from hatch for either 10 (0-10) or 24 (0-24) hours, or from 10 hours post-hatch for 14 hours (10-24).

### Aldicarb paralysis assays

The aldicarb assays were performed as previously described (59). Strains were scored in parallel, with the researcher blinded to the genotype. Young adult animals (24 hrs after L4) were transferred to a nematode growth medium plate containing 1 mM aldicarb (ChemService) (>10 per trial for at least 3 trials). Movement was assessed after 1 hr. Paralysis was determined by prodding the head or tail.

### Quantitative RT-PCR

L1 stage animals were lysed in 2% SDS, 20% β-ME, 40 mM EDTA, 40 mM Tris-HCl pH 7.5, 2 mg/ml Proteinase K. RNA was isolated with Zymo Research RNA Clean and Concentrator Kit and eluted with 9 μl of RNase-free dH2O. DNAse treatment of isolated RNA was performed using Roche DNase I Recombinase. cDNA samples were prepared using reverse transcriptase (RT) synthesis with Roche Transcriptor High Fidelity cDNA Synthesis Kit and Thermo Scientific Random Hexamer Primer. RT-qPCR was performed according to the KAPA SYBR FAST qPCR Master Mix (2x) kit protocol. Reactions were performed in duplicate, with RT+ template, *act-1*, and No-RT template control. RT-qPCR was performed with a Bio-Rad CFX96 Real-Time System with a C1000 Touch Thermal Cycler. Primers for qPCR are available upon request. Representative experiments from at least three repetitions are shown.

### ChIP-seq analysis

modENCODE (www.modencode.org) ChIP-seq data were generated by anti-GFP immunoprecipitation from animals stably expressing DVE-1::GFP (strain OP398). The DVE-1 ChIP-seq dataset included two biological replicates at the late embryo stage as well as control animals. Significant peaks were called using PeakSeq and only peaks that were identified in both biological replicates were considered for analysis. DVE-1::GFP ChIP-seq data and experimental details can be found at http://intermine.modencode.org/release-33/report.do?id=77000654 (DCCid: modENCODE_4804). Peaks were considered mapped to genes if there was at least 80% overlap between the peak maximum read density and a 1 kb region upstream of transcriptional start site using the UCSC table browser intersect function. DVE-1 peaks assigned to promoters were used for de novo motif discovery. The sequences of the complete peak region were retrieved from modENCODE. De novo motifs were identified using the peak-motifs module of RSAT (Regulatory Sequence Analysis Tools).

