## Supplemental Figures for "Non-canonical Calcineurin B signaling governs developmental synapse elimination during circuit remodeling"

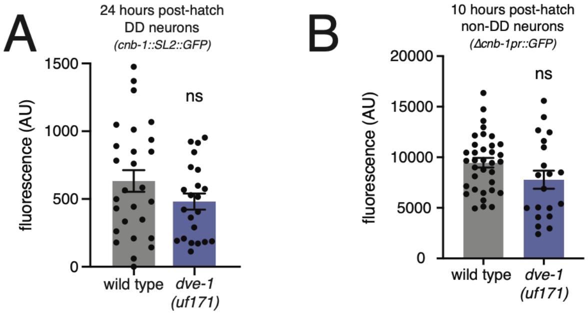



**Figure S1. Mutation of *dve-1* does not affect *cnb-1* expression in DD neurons following remodeling or in other ventral cord motor neurons**

(A) Quantification of *cnb-1::SL2::GFP* fluorescence intensity in L2 stage (24 hours) GABAergic DD motor neurons of wild type and *dve-1* mutants. Each point indicates a single neuron cell body. Bars indicate mean ± SEM. ns: not significant, Two-tailed Mann Whitney test.

(B) Quantification of Δ*cnb-1pr::GFP* fluorescence intensity in L1 stage (10 hrs) non-DD ventral cord neurons of wild type and *dve-1(uf171)* mutants. Each point indicates a single neuron cell body. Bars indicate mean ± SEM. ns: not significant, Two-tailed Mann Whitney test.

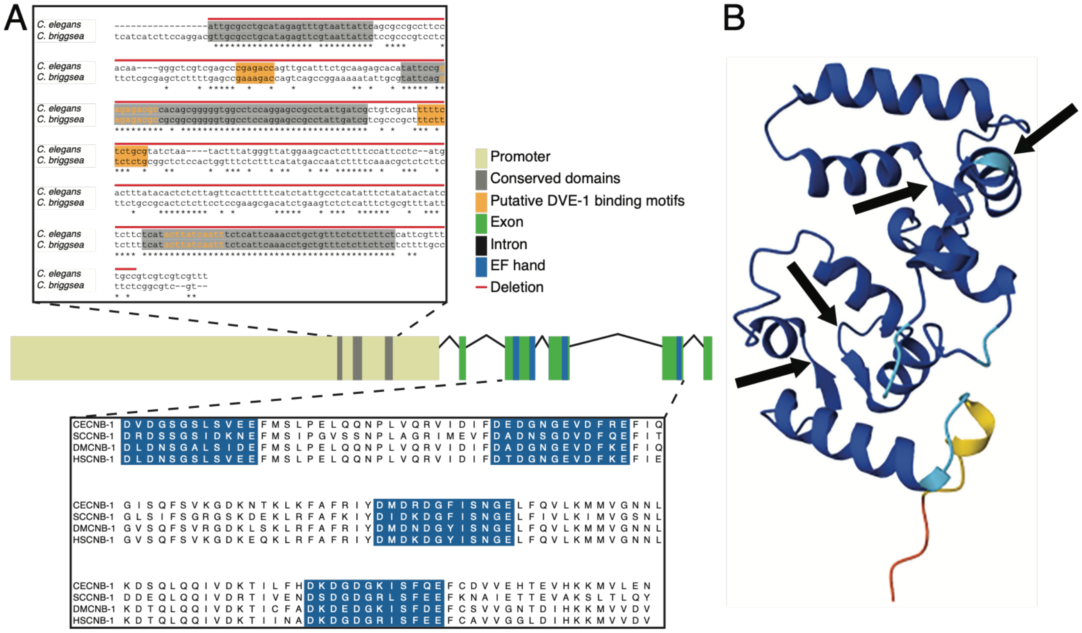


**Figure S2. *cnb-1*/Calcineurin B gene structure and domain organization of CNB-1 protein**

(A) Top, alignment of the *C. elegans cnb-1* and *C. briggsae Cbr-cnb-1* promoter regions. Regions with ≥93% identity are highlighted in grey. Orange highlights and lettering denote putative DVE-1 binding sites. Red lines atop sequence indicate deleted region in Δ*cnb-1pr::GFP* construct. Asterisks indicate sequence identity.

Middle, organization of *cnb-1* gene. Predicted *cnb-1* promoter region (beige), putative DVE-1 binding motifs within the promoter (grey), exons (green), introns (black) and EF hand domains (blue) are indicated.

Bottom, alignment of the *C. elegans* (CECNB-1), *S. cerevisiae* (SCCNB-1), *D. melanogaster* (DMCNB-1) and *H. sapien* (HSCNB-1) CNB-1 EF hand domains and flanking sequences. Region spans exons 2 to 4, represented using single letter amino acids. Blue boxes highlight conserved amino acid sequences of EF-hand domains.

(B) Protein structure of CNB-1 with EF-hand domain loops indicated by black arrows. Protein structure acquired from AlphaFold Protein Structure Database (AF-G5EDN6-F1-v6). Jumper, J *et al.* Nature (2021). Fleming, J *et al.* Journal of Molecular Biology (2025).

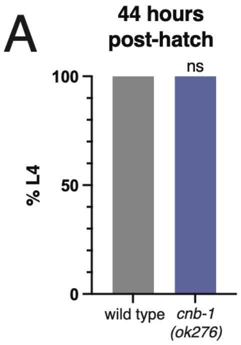


**Figure S3. Mutation of *cnb-1* does not slow overall animal development**

(A) Quantification of L4 stage animals of wild type (gray) and *cnb-1(ok276)* mutants (blue) at 44 hrs post-hatch. Percentages are calculated according to the distribution of L4 animals among the total population. ns: not significant, Fisher’s exact test.

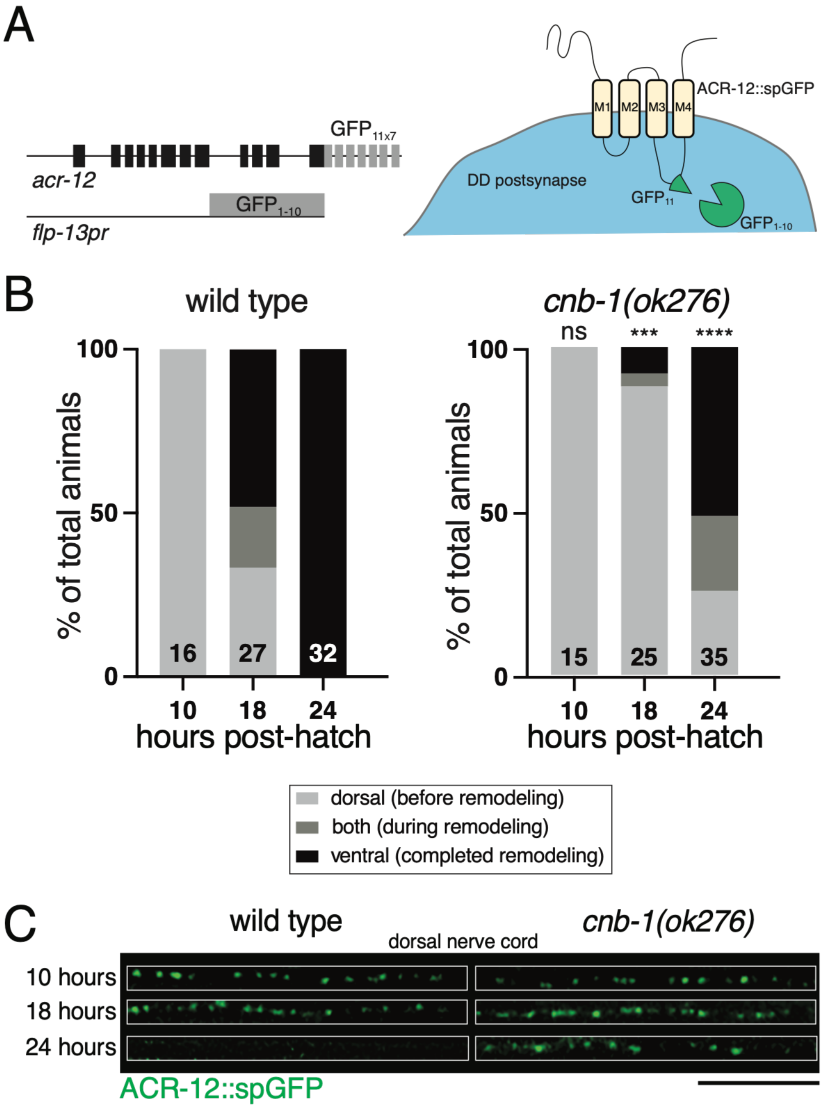



**Figure S4. Remodeling time course of endogenously labeled iAChRs in DD neurons**

(A) Cartoon schematic of split-GFP system indicating ACR-12 protein tagged with 7 copies of GFP11, and the GABAergic motor neuron promoter (*flp-13pr*) driving GFP1-10. These two components associate cell-specifically to label endogenous ACR-12 receptor clusters in GABAergic motor neurons.

(B) Quantification of iAChR remodeling in the DD neurons of wild type (left) and *cnb-1* mutants (right). Percentages are calculated according to the dorsoventral distribution of iAChR clusters as dorsal only (light grey), dorsal and ventral (dark grey), or ventral only (black).

(C) Representative images of dorsal nerve cord iAChR clusters for wild type (left) and *cnb-1* mutants (right) at the times indicated. ***$p<0.001$, ****$p<0.0001$, ns: not significant, Fisher’s exact test. Scale bar, 10 μm.

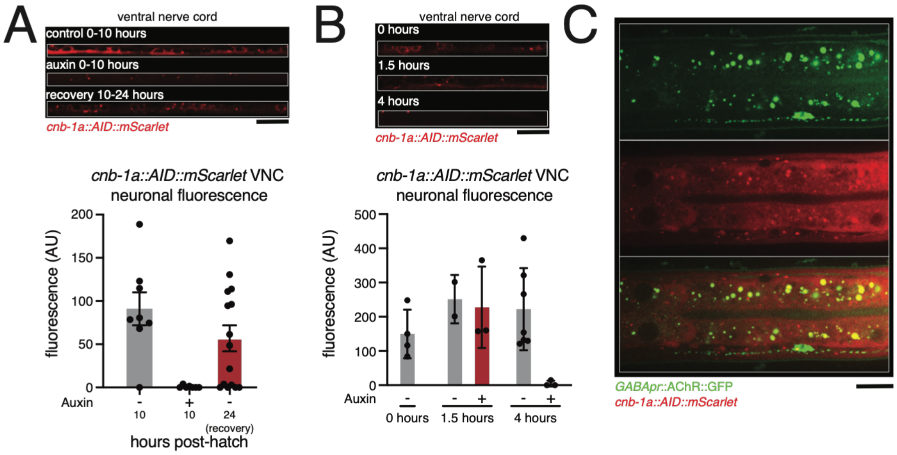


**Figure S5. Temporal dynamics of CNB-1 protein degradation and recovery**

(A) Top, representative images of ventral nerve cord *cnb-1a::AID::mScarlet* fluorescence (red) for the auxin treatment conditions indicated. Scale bar, 10 µm.

Bottom, quantification of *cnb-1a::AID::mScarlet* fluorescence intensity in the ventral nerve cord at 10 hours after hatch in the absence (grey) or presence of auxin treatment (10 hrs, black), or following a recovery period of 14 hours without auxin (red). Bars indicate mean ± SEM. Each data point represents a single animal.

(B) Top, representative images of ventral nerve cord *cnb-1a::AID::mScarlet* fluorescence from newly hatched animals without auxin treatment (– auxin) or following auxin treatment for 1.5 or 4 hrs. Scale bar, 10 µm.

Bottom, quantification of *cnb-1a::AID::mScarlet* fluorescence intensity in the ventral nerve cord of newly hatched animals without auxin treatment (– auxin, grey) or ±auxin treatment for 1.5 or 4 hrs. Bars indicate mean ± SEM. Each data point represents a single animal.

(C) Representative image of an L2 stage *cnb-1a::AID::mScarlet;resi7* animal exposed to auxin from hatch for 24 hrs, expressing:

Top, *GABApr*::AChR::GFP(*flp-13* promoter labeling iAChRs of GABAergic DD neurons, green).

Middle, *cnb-1a::AID::mScarlet*(*cnb-1* expressing mScarlet)

Bottom, merge Scale bar, 10μm.

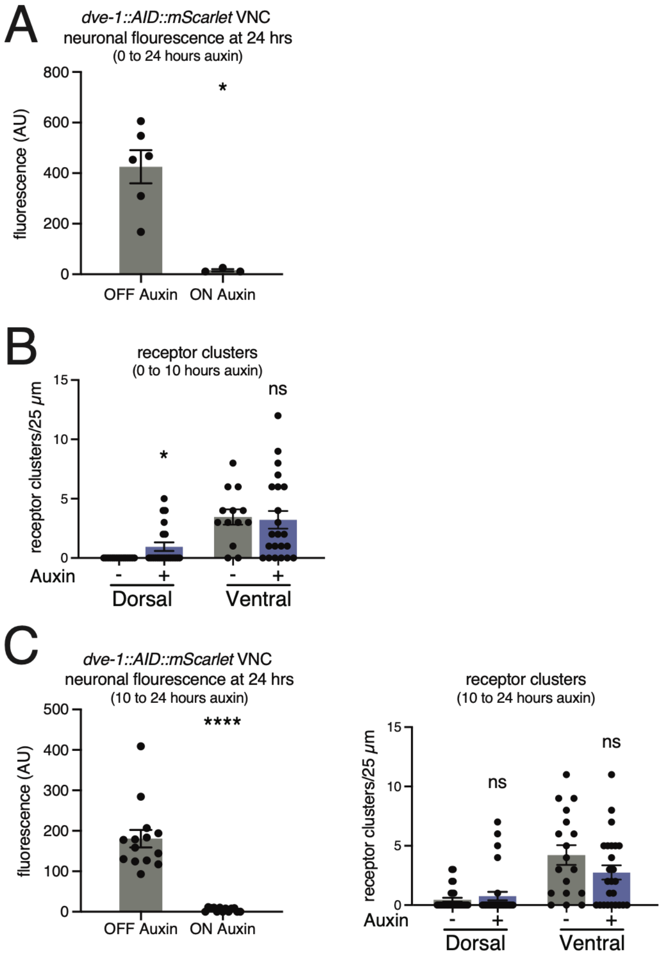



**Figure S6. Quantification of dorsal and ventral iAChR clusters following timed DVE-1 degradation**

(A-C) *dve-1::AID::mScarlet* animals exposed to auxin continuously from hatch for 24 hrs (A), from 0-10 hrs after hatch (B), from 10-24 hours after hatch (C). A and C (left), quantification of *dve-1::AID::mScarlet* fluorescence intensity in L2 stage (24 hours) GABAergic DD neuron cell bodies of animals without auxin treatment (grey) or following auxin exposure (blue). Bars indicate mean ± SEM. *$p<0.05$, ****$p< 0.0001$, Two-tailed Mann-Whitney Test. Each data point represents a single animal. B and C (right), quantification of iAChR clusters in the dorsal and ventral processes of DD neurons for L2 stage (24 hours) *dve-1::AID::mScarlet* animals without auxin treatment (grey) or following auxin exposure (blue). iAChRs are not properly eliminated from the dorsal nerve cord of L2 stage animals exposed to auxin for 10 hours from hatch. Bars indicate mean ± SEM. *$p<0.05$, ns: not significant, Two-tailed Mann-Whitney test. Each data point represents a single animal.

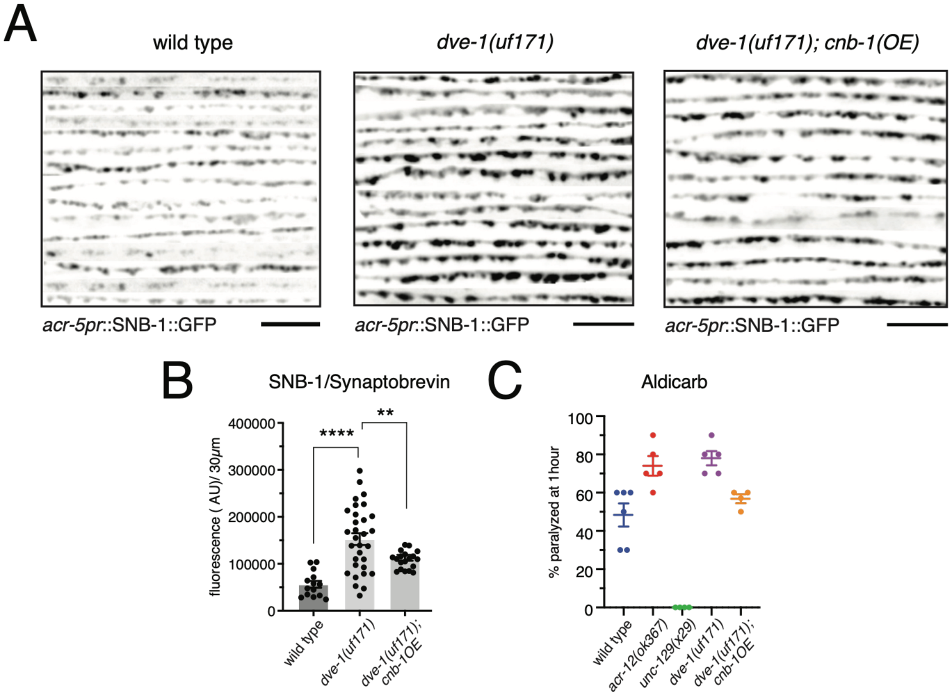


**Figure S7. Forced overexpression of *cnb-1* in GABAergic neurons of *dve-1* mutants is sufficient for partial restoration of cholinergic SV removal**

(A) Fluorescent images of synaptic vesicles (SNB-1::GFP) in the dorsal nerve cord of L4 stage wild type, *dve-1(uf171)* mutant and *dve-1(uf171);cnb-1* (OE) animals. Images on each line are from different animals. Scale bar, 5 µm.

(B) Scatterplot of fluorescence intensity of cholinergic synaptic vesicles (SNB-1::GFP) per 30 µm in the dorsal nerve cord of DB motor neurons of L4 stage wild type, *dve-1(uf171)* mutant and *dve-1(uf171);cnb-1*(OE) animals. Each data point indicates a single animal. WT, $n = 14$; *dve-1* mutants, $n = 31$; *dve-1;cnb-1OE* mutants, $n = 19$. Bars indicate mean ± SEM. **$p<0.01$, ****$p<0.0001$, ANOVA with Dunnett’s multiple comparisons test.

(C) Percentage of animals paralyzed in the presence of aldicarb (1mM) for one hour in wild type, *unc-29(x29)* mutants, *acr-12(ok367)* mutants, *dve-1(uf171)* mutants, and *dve-1(uf171); cnb-1(OE)* animals are shown. Each data point represents a single trial, at least 10 animals per trial. Data represent mean ± SEM
