## Supplemental file 1 for "Non-canonical Calcineurin B signaling governs developmental synapse elimination during circuit remodeling"

### Supplemental file 1: Strain list

| Strain | Genotype | Description | Transgene |
|---|---|---|---|
| IZ3227 | *acr-5::SNB-1::GFP(ufEx1319)* | cholinergic specific SNB-1::GFP expression | pAP264 @ 15 ng/µL |
| IZ3526 | *dve-1(uf171)* | EMS induced mutation in *dve-1* gene | |
| IZ3574 | *dve-1(uf171);flp-13pr::ACR-12::GFP (ufIs126)* | DD-specific ACR-12::GFP expression | *ufIs126*: multi-copy integrated array of pCL32(*flp-13pr::ACR-12::GFP*) |
| IZ3592 | *flp-13pr::ACR-12::GFP (ufIs126)* | DD-specific ACR-12::GFP expression | *ufIs126*: multi-copy integrated array of pCL32(*flp-13pr::ACR-12::GFP*) |
| IZ3926 | *dve-1(uf171);acr-5::SNB-1::GFP (ufEx1319)* | cholinergic specific SNB-1::GFP expression | pAP264 @ 15 ng/µL |
| IZ4231 | *cnb-1pr::GFP;unc-47pr::NLS::mCherry(ufEx1797)* | native expression of CNB-1; GABA-specific nuclear mCherry | pKA93@50ng/µL;pKA73@50ng/µL |
| IZ4291 | *cnb-1pr::GFP;unc-47pr::NLS::mCherry(ufEx1797);dve-1(uf171)* | native expression of CNB-1; GABA-specific nuclear mCherry | pKA93@50ng/µL;pKA73@50ng/µL |
| IZ4369 | *flp-13pr::ACR-12::GFP (ufIs231)* | DD-specific ACR-12::GFP expression | *ufIs231*: multi-copy integrated array of pCL32(*flp-13pr::ACR-12::GFP*) |
| IZ4384 | *cnb-1(ok276);ufIs231* | DD-specific ACR-12::GFP expression | *ufIs231*: multi-copy integrated array of pCL32(*flp-13pr::ACR-12::GFP*) |
| IZ4395 | *cnb-1Δpr::GFP;unc-47pr::NLS::mCherry(ufEx1869)* | cnb-1deltapr::GFP cnb-1 promoter with missing elements defined as cnb-1deltapr, GABA-specific nuclear mCherry | pKA117@50ng/µL;pKA73@50ng/µL |
| IZ4418 | *dve-1(uf171);cnb-1OE(ufEx1856);acr-5::SNB-1::GFP(ufEx1319)* | cholinergic specific SNB-1::GFP expression | pAP264@15ng/µL;pKA97@50ng/µL |
| IZ4425 | *cnb-1Δpr::GFP;unc-47pr::NLS::mCherry(ufEx1869);dve-1(uf171)* | cnb-1deltapr::GFP cnb-1 promoter with missing elements defined as cnb-1deltapr, GABA-specific nuclear mCherry | pKA117@50ng/µL;pKA73@50ng/µL |
| IZ4503 | *dve-1(uf171);ufIs126:cnb-1OE(ufEx1856)* | DD-specific ACR-12::GFP expression; GABA overexpression of CNB-1 | pKA97@50ng/µL |
| IZ4571 | *dve-1(syb7515);resi7;ufIs126* | DVE-1-specific AID::mScarlet tag, pan-neuronal TIR1 expression, DD-specific ACR-12::GFP expression | *ufIs126*: multi-copy integrated array of pCL32(*flp-13pr::ACR-12::GFP*) |
| IZ4683 | *tax-6(ok2065);ufIs231* | DD-specific ACR-12::GFP expression | *ufIs231*: multi-copy integrated array of pCL32(*flp-13pr::ACR-12::GFP*) |
| IZ4693 | *cnb-1(ok276);tax-6(ok2065);ufIs231* | DD-specific ACR-12::GFP expression | *ufIs231*: multi-copy integrated array of pCL32(*flp-13pr::ACR-12::GFP*) |
| IZ4728 | *cnb-1a(syb9567);resi7;ufIs231* | genomic insertion of AID::mScarlet into *cnb-1* locus, pan-neuronal TIR1 expression, DD-specific ACR-12::GFP expression | *ufIs231*: multi-copy integrated array of pCL32(*flp-13pr::ACR-12::GFP*) |
| IZ4776 | *cnb-1(ok276);ufIs231;ufEx2015* | DD-specific ACR-12::GFP expression, native expression of genomic cnb-1 | pKA95@50ng/µL<br>*ufIs231*: multi-copy integrated array of pCL32(*flp-13pr::ACR-12::GFP*) |
| IZ4779 | *cnb-1(ok276);ufIs231;ufEx2018* | DD-specific ACR-12::GFP expression, GABA specific expression of genomic cnb-1 | pKA97@50ng/µL<br>*ufIs231*: multi-copy integrated array of pCL32(*flp-13pr::ACR-12::GFP*) |

| | | | |
|---|---|---|---|
| IZ4781 | *acr-12b(syb9569);ufex1996* | genomic insertion of 11 copies of GFP11 into *acr-12* gene, DD-specific expression of GFP1-10 | pSH87@20ng/µL |
| IZ4783 | *cnb-1(ok276);ufIs231;ufEx2020* | DD-specific ACR-12::GFP expression, cholinergic specific expression of genomic cnb-1 | pKA107@50ng/µL<br>*ufIs231*: multi-copy integrated array of pCL32(*flp-13pr::ACR-12::GFP*) |
| IZ4857 | *cnb-1(ok276);acr-12b(syb9569);ufex1996* | genomic insertion of 11 copies of GFP11 into *acr-12* gene, DD-specific expression of GFP1-10 | pSH87@20ng/µL |
| IZ4858 | *cnb-1a(syb9585);ufIs128* | genomic insertion of splice linked GFP into *cnb-1* gene, DD-specific expression of mcherry | *ufIs128*: multi-copy integrated array of pAP31(*flp-13pr::mcherry*) |
| IZ4859 | *cnb-1a(syb9585);ufIs128;dve-1(uf171)* | genomic insertion of splice linked GFP into *cnb-1* gene, DD-specific expression of mcherry, in *dve-1* mutant | *ufIs128*: multi-copy integrated array of pAP31(*flp-13pr::mcherry*) |
