## Supplemental file 2 for "Non-canonical Calcineurin B signaling governs developmental synapse elimination during circuit remodeling"

### Supplemental file 2: Plasmid list

| Plasmid | Entry Vector Component | Destination Vector Component |
| --- | --- | --- |
| pAP264 | acr-5 promoter | snb-1::GFP |
| pAP31 | flp-13 promoter | mCherry |
| pCL32 | flp-13 promoter | acr-12-GFP (ICL) |
| pKA107 | unc-17 beta promoter | cnb-1 gene + 3'-UTR |
| pKA117 | cnb-1 promoter (modified regions) | GFP |
| pKA73 | unc-47 promoter | NLS::mCherry |
| pKA93 | cnb-1 promoter | GFP |
| pKA94 | cnb-1 promoter | GFP |
| pKA95 | cnb-1 promoter | cnb-1 gene + 3'-UTR |
| pKA97 | unc-47 promoter | cnb-1 gene + 3'-UTR |
| pSH87 | flp-13 promoter driving GFP1-10 | |
