## Supplemental file 3 for "Non-canonical Calcineurin B signaling governs developmental synapse elimination during circuit remodeling"

### Supplemental file 3: Primer list

| Primer | Sequence | Gene/Strain |
| --- | --- | --- |
| OMF 2539 | caaagttaggtagtcgggtgc | *dve-1(uf171)* |
| OMF 2540 | ATGAATCTCATCATCGGCTGG | |
| OMF 406 | GACTACGTGGATCGAGGATACTTC | *Tax-6(ok2065)* |
| OMF 407 | GATAGAACAAACGACAACGGGTAC | |
| OMF 408 | CAGCCATCAGCTCGTCGTCAGAAC | |
| OMF 3675 | TACTCTTCAGGTCGTTGAGC | *cnb-1::GFP11x7(syb9600)* and *cnb-1::SL2::GFP(syb9585)* |
| OMF 3685 | GAGCAAGAGAGCCAGAAAGAGA | |
| OMF 3684 | GTACAGCGCAATTCTCACCTCC | *acr-12::GFP11x7(syb9569)* |
| OMF 3668 | GTATCGCAACAAGGCCAAAG | |
| OMF 3017 | agacatgaactcttcaacggacag | *cnb-1(ok276)* |
| OMF 3019 | agtattgtatttccgaaccgctgc | |
| OMF 3351 | CCGTCTCAAGCGTATGGTCGTC | resi7 |
| OMF 3394 | GAAGTGGGAGAGCCAGTGTC | |
| OMF 3669 | TACTCTTCAGGTCGTTGAGC | *cnb-1::AID::mScarlet(syb9567)* |
| OMF 3685 | GAGCAAGAGAGCCAGAAAGAGA | |
| OMF 3626 | CGGAAACGGAGAAGTCGACTTC | *cnb-1* (QPCR) |
